# Adgrg6 and Fgfr2 form a morphogenetic AND gate for epithelial fusion

**DOI:** 10.64898/2026.12.13.773695

**Authors:** Justine D. Ramos, Casper Simmons, Ibrahim S. Abuzahriyeh, Neha S. Dandu, Sasha B. Sengelmann, Samara E. Williams, Erin Hong, Eun Seok Bae, Evan Huang, Nathanael Harrison, Cyna R. Shirazinejad, Coral N. Halanych, Rodrigo Moreno Campos, Maile N. Matubrew, David Q. Matus, Eric Betzig, Srigokul Upadhyayula, Ian A. Swinburne

**Affiliations:** Department of Molecular and Cellular Biology, University of California, Berkeley, CA, USA; Janelia Research Campus, Howard Hughes Medical Institute, Ashburn, VA, USA; Department of Physics, University of California, Berkeley, CA, USA; Helen Wills Neuroscience Institute, University of California, Berkeley, CA, USA; Molecular Biophysics and Integrated Bioimaging Division, Lawrence Berkeley National Laboratory, Berkeley, CA, USA; Chan Zuckerberg Biohub, San Francisco, CA, USA

**Keywords:** epithelial fusion, morphogenesis, tissue topology, junctional remodeling, cell-cell adhesion, Boolean logic, Adgrg6, Fgfr2, semicircular canals, zebrafish

## Abstract

Epithelial tissue fusion permanently changes organ topology, yet how cells coordinate the assembly and disassembly of adhesions to accomplish fusion remains unclear. Using live imaging, genetics, and acute perturbations during zebrafish semicircular canal morphogenesis, we identify two signaling pathways that govern complementary aspects of epithelial fusion. In the absence of Adgrg6 signaling, opposing epithelial buds grow past one another without establishing stable contacts. Conversely, in the absence of Fgfr2 signaling, buds establish new contacts but fail to relinquish existing ones. Through distinct mechanisms of cytoskeletal and junctional remodeling, Adgrg6 regulates the assembly of new adhesions, whereas Fgfr2 regulates the disassembly of existing adhesions. These independently regulated cellular operations are both necessary, but neither alone is sufficient for fusion. The two pathways thus constitute a morphogenetic AND gate, revealing how tissues implement Boolean logic to transform organ topology.

**Highlights:**

1. Epithelial fusion requires the exchange of cellular neighbors.
2. Adgrg6-cAMP signaling promotes the assembly of new epithelial contacts.
3. Fgfr2 signaling promotes the disassembly of existing epithelial contacts.
4. Adgrg6 and Fgfr2 are a morphogenetic AND gate for epithelial fusion.

## Introduction

The generation of biological form requires not only changes in tissue shape and size but also changes in tissue topology. In 1917, D’Arcy Thompson described how the diversity of biological form could be studied in terms of growth and continuous geometric deformation(Thompson, 1917). More than half a century later, the mathematician René Thom emphasized the importance of discontinuous transformations in morphogenesis, considering processes as diverse as neural crest delamination, neural tube closure, the formation of body cavities, and the segmentation of the paraxial mesoderm into somites(Thom, 1975). Such transformations establish fundamental features of organ architecture, determining which tissues are connected, which compartments are separated, and the routes through which fluids and cells can move. Although considerable progress has been made in understanding how cells alter tissue geometry, much less is known about how cells transform tissue topology.

Epithelial fusion, in which opposing epithelia merge to form a continuous tissue, is a striking example of a topological transformation during organogenesis(Martin and Wood, 2002; Ray and Niswander, 2012; Cote and Feldman, 2022). Epithelial fusion closes the neural tube (Pyrgaki, Liu and Niswander, 2011; Massarwa and Niswander, 2013; Smith *et al*., 2021), assembles a face (Farbman, 1968; Bush and Jiang, 2012; Teng *et al*., 2025), connects the gut to the exterior (Cote *et al*., 2026), partitions the foregut into the esophagus and trachea (Nasr *et al*., 2019a; Edwards *et al*., 2025; Yan *et al*., 2025), and sculpts the semicircular canals (SCC) of the inner ear (Waterman and Bell, 1984; Chang *et al*., 2004; Geng *et al*., 2013; Nishitani *et al*., 2017). The importance of precisely controlling epithelial fusion is underscored by developmental abnormalities arising from failed fusion, such as spina bifida and cleft palate, or inappropriate fusion, as in certain fistulas(Bush and Jiang, 2012; Greene and Copp, 2014; Scharl and Rogler, 2014; Copp *et al*., 2015; van Lennep *et al*., 2019; Cote and Feldman, 2022; McGregor, Tandon and Simmons, 2023). Like many other forms of cellular rearrangement, epithelial fusion requires cells to establish contacts with new neighbors while selectively relinquishing contacts with existing ones. What distinguishes epithelial fusion is that these local rearrangements permanently alter tissue topology. These complementary cellular operations could be coupled through a common regulatory mechanism or independently regulated by distinct signaling pathways whose activities converge to accomplish epithelial fusion.

During cell intercalation, neolamination, and tissue fusion, epithelial cells remodel their adhesive relationships while maintaining tissue integrity(Kalluri and Weinberg, 2009; Marinari *et al*., 2012; Gonzalez and Medici, 2014; Miao, Godt and Montell, 2020). These processes often involve the endocytic removal, trafficking, and redeployment of adhesion molecules through recycling pathways(Langevin *et al*., 2005; Ossipova *et al*., 2014; Nasr *et al*., 2019b; Edwards *et al*., 2025). During *Drosophila* dorsal closure and vertebrate neural tube closure, leading-edge cells extend dynamic filopodia and lamellipodia that initiate interactions between opposing epithelia(Jacinto *et al*., 2000; Hakeda-Suzuki *et al*., 2002; Woolner, Jacinto and Martin, 2005; Massarwa and Niswander, 2013; Rolo *et al*., 2016). How the assembly and disassembly of epithelial contacts are coordinated during fusion remains unclear. The development of the SCCs, which enable the sensation of angular head acceleration, provides a particularly tractable paradigm for studying epithelial fusion. In zebrafish, SCC fusion occurs in relative isolation at three spatially and temporally distinct sites within the optically accessible otic vesicle, each undergoing a stereotyped sequence of bud extension, contact, and epithelial fusion(Waterman and Bell, 1984; Haddon and Lewis, 1996; Geng *et al*., 2013; Nishitani *et al*., 2017; Munjal *et al*., 2021, 2026; Jones *et al*., 2022).

Here, by combining quantitative live imaging of genome-edited zebrafish with genetic and acute perturbations of signaling, we identify two pathways controlling distinct aspects of epithelial fusion. Adgrg6–cAMP signaling promotes adhesion assembly between newly contacting cells of opposing tissues, whereas Fgfr2 signaling promotes adhesion disassembly between pre-existing neighbors. In the absence of Adgrg6, opposing buds extend past one another without establishing stable attachments. In contrast, buds lacking Fgfr2 establish new contacts but fail to release their original neighbors. Gain-of-function and loss-of-function experiments support the independent regulation of these complementary operations, both of which are necessary but neither alone is sufficient for fusion. Together, the two pathways constitute a morphogenetic AND gate that controls a discrete transformation in organ topology.

## Results

### Epithelial fusion involves the exchange of cellular neighbors through localized adhesion and polarity remodeling

Three times during zebrafish inner ear development, opposing epithelial buds fuse to form a continuous tissue pillar, generating the three semicircular canals (SCCs) required to detect angular head acceleration in three dimensions (Figure 1A). These fusion events increase the topological genus of the otic vesicle, a measure of the number of handles in a surface, from zero to three (Figure 1A’). Unlike in chick and mouse, where fusion occurs at the edges of extensive epithelial fusion plates, zebrafish SCC fusion occurs directly between opposing tip cells that are retained in the resulting epithelial pillar (Chang *et al*., 2004; Nishitani *et al*., 2017). Considering the entire bud tip is only composed of cells that will be retained in the final epithelial pillar, the core components of the topological transformation are front and center in zebrafish: the site of cell–cell contact, communication, movement, and adhesion remodeling. To resolve these rearrangements at the subcellular level, we combined quantitative live imaging with endogenous fluorescent tagging of adhesion and cytoskeletal proteins.

**Figure 1:**
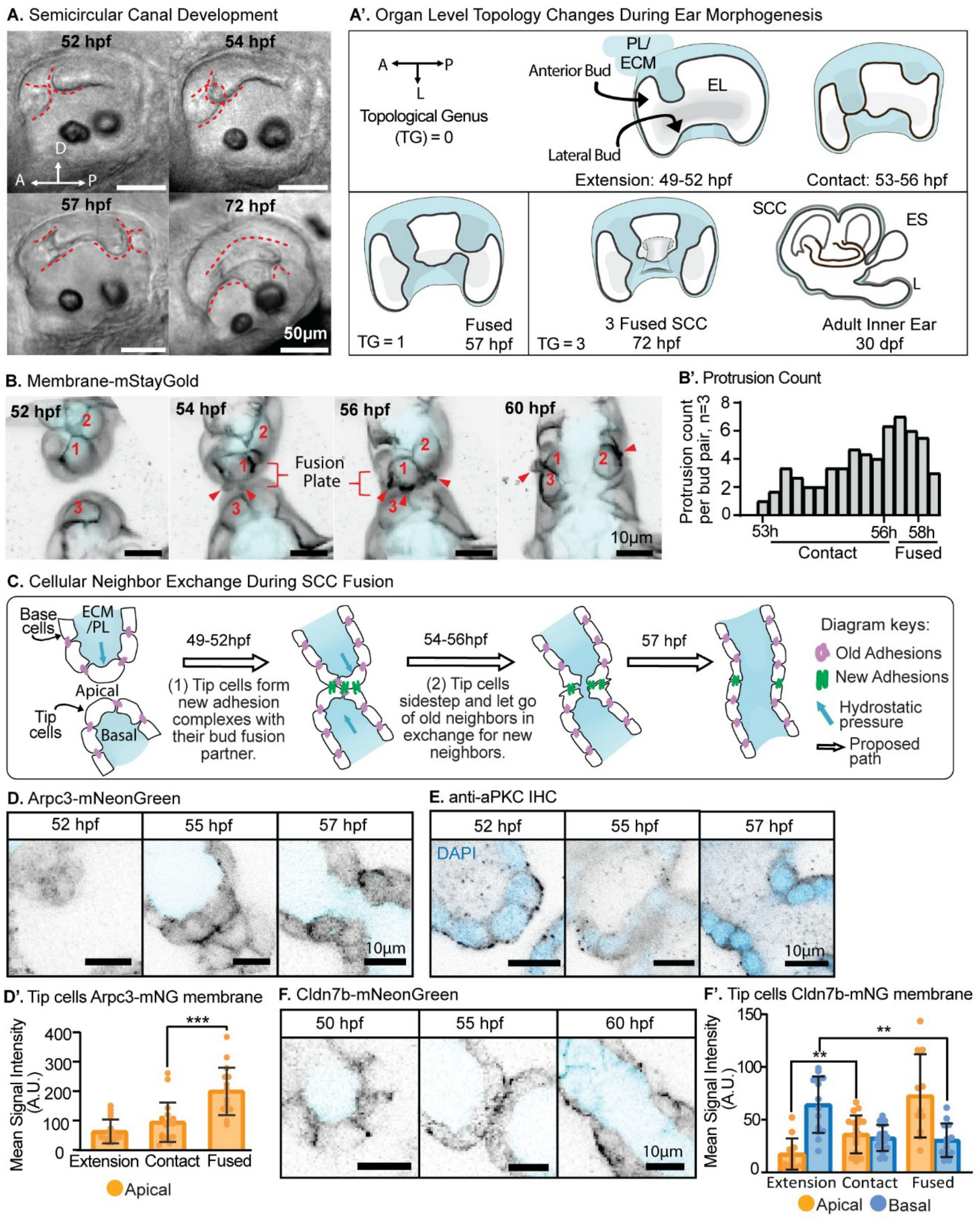
Epithelial fusion involves the exchange of cellular neighbors through localized adhesion and polarity remodeling. (A)Brightfield micrographs of semicircular canal (SCC) morphogenesis stages and (A’) cartoon schematics highlighting the changes in topological genus during SCC morphogenesis. Red dashed lines outline the SCC buds. Perilymph/Extracellular Matrix (PL/ECM), Endolymph fluid (EL), Semicircular canal (SCC), Endolymphatic sac (ES), Lagena (L). (B) 3D rendering of confocal images of *Tg(eef1a1l1:2xmem-mstaygold)* across anterior-lateral bud SCC development; membrane (black), perilymph fluid (blue), red numbers track the same cell across time, and red arrows highlight membrane protrusions. (B’) Quantified membrane protrusions at the SCC bud fusion interface, in three bud pairs, across SCC development. (C) Cartoon schematic of proposed cell behavior changes during SCC fusion. (D) Representative live confocal images of genome-edited fish (with blue perilymph dye), *arpc3-mNG,* at extension, contact, and fused stages. (D’) Quantified apical membrane signal of Arpc3-mNG at extension, contact n=9, and fused stage n=8; extension vs contact p=0.126, contact vs fused ***p=0.0001. (E) Confocal micrographs of immunohistochemistry stains of anti-aPKC (black) with dapi (blue). (F-F’) Quantified membrane signal measurements of *cldn7b-mNG:* apical vs basal at extension (****p<0.0001), contact (p=0.6201), and fused (**p=0.0015) n=9; apical membrane extension vs contact **p=0.0065; basal membrane extension vs fused **p=0.0015, extension vs contact p=0.6214. All membrane signal measurements had background signal subtracted and apical membrane signals at the contact stages were divided by two. Statistical analyses were based on Mann-Whitney tests. Arbitrary units (A.U.).

Long-term, high-resolution confocal imaging of embryos expressing membrane-localized StayGold *(Tg(eef1a1l1:2xmem-staygold)^bbc302^)* revealed three successive stages of SCC morphogenesis: extension, contact, and fusion (Video S1, Figure 1B). During extension, opposing epithelial buds grow into the otic vesicle. During contact, tip cells from opposing epithelial buds establish attachments between their apical surfaces. During fusion, tip cells move relative to one another, establishing new contacts with cells from the opposing bud while letting go of their original neighbors (Video S1; Figure 1B,C). These observations reveal that epithelial fusion requires not simply the convergence of two tissues but a coordinated exchange of cellular neighbors. Moreover, upon contact, tip cells extend elaborate, dynamic lamellipodial protrusions from apical membranes at the fusion interface (Figure 1B-1B’).

To resolve the cytoskeletal remodeling associated with these cellular rearrangements, we first examined Arpc3, a component of the Arp2/3 complex that nucleates branched actin networks(Akamatsu *et al*., 2020; Paluck *et al*., 2021). Comparison of Arpc3-mNG (*arpc3-*mNeonGreen^bk808^) along basal, lateral, and apical membranes revealed pronounced increase in apical enrichment during contact and fusion (Figure 1D-D’; Figure S1A-A3, S1C-C2; Video S2). This enrichment coincided spatially and temporally with the emergence of lamellipodia at the fusion interface.

Cell polarity changes have been shown to be necessary to ensure proper tissue fusion (Murdoch, 2001; Butler and Wallingford, 2018; Edwards *et al*., 2025). To determine whether apical-basal polarity changes during SCC fusion, we examined the localization of atypical protein kinase C (aPKC), which can limit the apical localization of adhesion proteins and actin organization(Georgiou *et al*., 2008; Morais-de-Sá, Mirouse and St Johnston, 2010; Raman *et al*., 2016). Immunohistochemistry (IHC) revealed that aPKC was enriched along the endolymph-facing, topologically apical surface of extending SCC buds, but was locally lost at the fusion interface during contact and restored following fusion (Figure 1E, 55 hpf panel and Figure S2D). Thus, the establishment of contacts between opposing apical surfaces coincides with a transient, localized loss of an apical polarity determinant. Live imaging of ZO1-tdTomato (*TgKI(tjp1a-tdTomato) ^pd1224^)* further revealed enrichment of ZO-1 around the perimeter of the fusion interface compared to pre-contact buds or outside of the interface (Figure S2C-C1). Together, these observations reveal a transient, spatially restricted change in epithelial polarity and tight junction organization during SCC fusion.

We next asked whether other adhesion proteins are redistributed during contact and fusion stages. To follow junctional remodeling in vivo, we imaged Cldn7b-mNG in genome-edited fish (*claudin7b-mNeonGreen*^bk805^). The dynamically regulated Claudin-7b (Cldn7b) can localize with basolateral integrin-associated complexes and apical tight junctions, making it well suited to mediate the cell connectivity remodeling required for epithelial fusion(Ding *et al*., 2012; Li *et al*., 2018). Although claudins generally confer weaker intercellular adhesion than classical cadherins (∼2.6 nN vs. ∼29 nN separation force) their calcium-independent adhesive properties may elevate their importance at epithelial interfaces exposed to low-calcium environments like endolymph(Chu *et al*., 2004; Martinez-Rico *et al*., 2005; Cruz *et al*., 2009; Vedula *et al*., 2009). During contact and fusion, Cldn7b fluorescence decreased along basal membranes and increased along apical membranes (Figure 1F-F’ and Figure S1B-B3 and S1C-C2). Although cadherin is required for intestinal epithelial fusion in *C. elegans*, we observed no detectable redistribution of Cdh1 during SCC fusion (*TgKI(cdh1-yfp)^xt17Tg^*, Figure S2E-F)(Naturale, Pickett and Feldman, 2023). Thus, the remodeling of epithelial adhesions during SCC fusion is accompanied by selective redistribution of Cldn7b rather than a general redistribution of junctional proteins.

We also examined integrin and laminin to determine whether fusion is associated with basement membrane reorganization, which has been implicated in SCC fusion in chick and mouse (Martin and Swanson, 1993; Salminen *et al*., 2000). Integrin β1b remained enriched along basal membranes throughout SCC morphogenesis, with a modest increase in apical fluorescence in tip cells as the buds progressed from extension to fusion (*TgKI(itgb1b-sfGFP) ^sk108^,* Figure S1D-D1). Meanwhile, live images of laminin gamma 1 *(lamC1-mStayGold ^bbc407^),* as well as laminin IHC images, showed low levels along the SCC buds’ basal membrane until after the SCC buds have fused (Figure S2A-A1 and S2B-B1). This suggests the establishment of a more mature basement membrane once fusion is completed. Together, these observations identify two complementary aspects of epithelial remodeling during fusion: the enrichment of adhesion and actin-associated proteins to newly forming contacts and the depletion of adhesion proteins from pre-existing membrane domains.

### Distinct fusion defects reveal complementary functions of Adgrg6 and Fgfr2

The coordinated remodeling of epithelial contacts and associated subcellular reorganization during fusion raised the question of whether the formation of new contacts and the release of existing contacts are regulated by a common mechanism or by distinct signaling pathways. Previous studies implicated two signaling pathways for SCC morphogenesis. Loss of Adgrg6 prevents SCC fusion, a defect that can be rescued by pharmacological elevation of cAMP, whereas inhibition of FGF signaling disrupts canal morphogenesis in chick(Chang *et al*., 2004; Geng *et al*., 2013). Given the established roles of cAMP in stabilizing epithelial adhesions and of FGF signaling in promoting adhesion remodeling, we asked whether these pathways regulate distinct aspects of epithelial fusion (Duffey *et al*., 1981; Boyer *et al*., 1997; Iseki, Wilkie and Morriss-Kay, 1999, 1999; Enserink *et al*., 2004; Rice *et al*., 2004, 2004; Webb *et al*., 2004; Fukuhara *et al*., 2005; Kooistra, Dubé and Bos, 2007; Crisera *et al*., 2008; Mendoza *et al*., 2011; Holmes *et al*., 2018).

Loss of Adgrg6 or Fgfr2 produced strikingly different defects in epithelial fusion. In *adgrg6* morphants (*adgrg6-MO*), opposing buds extended past one another without establishing stable contacts. In contrast, in *fgfr2* mutants, opposing buds established extensive contacts but failed to coalesce into continuous epithelial pillars (Figures 2A, 2A′; and Figure S3A). Thus, loss of either receptor prevented fusion, but appeared to disrupt a different aspect of epithelial remodeling.

**Figure 2:**
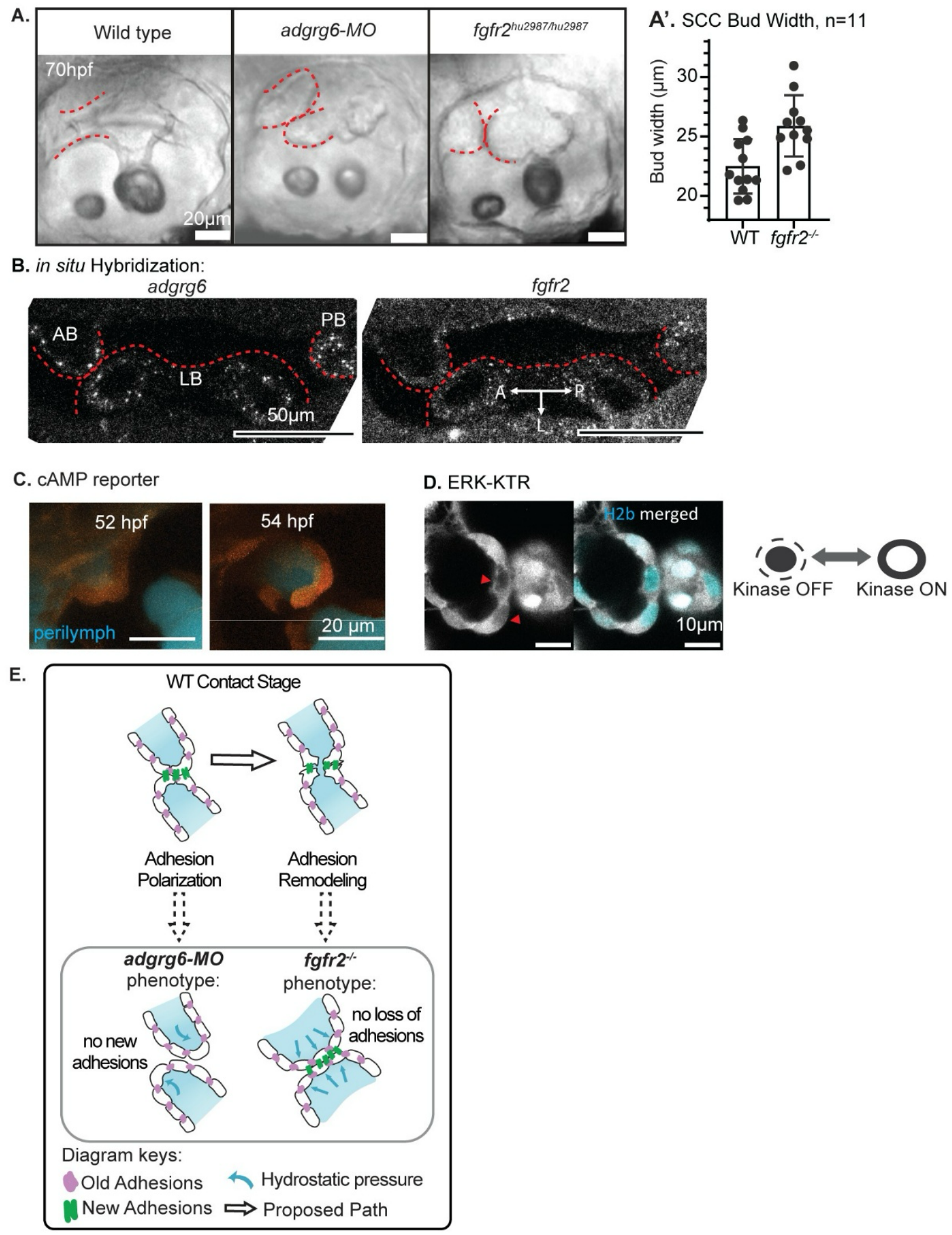
Distinct SCC fusion failure phenotypes reveal complimentary functions of Adgrg6 and Fgfr2. (A) SCC fusion failure phenotypes of *adgrg6-mo* and *fgfr2^-/-^* vs. wildtype at 70 hpf. Red dashes outline the SCC fused and unfused buds. (A’) Measurements of SCC bud pillar width of WT vs *fgfr2-/-* embryos. (B) *In situ* hybridization chain reaction (HCR) stains show *fgfr2* and *adgrg6* expression in the developing SCC buds. Red dashes outline the anterior bud (AB) in contact with lateral bud (LB), while the posterior bud (PB) is at the extension stage. (C) Live images of a cAMP reporter *Tg(eef1a1l1:gcAMPing-GFP-p2a;h2b-mkate2)* (shown in orange with blue perilymph dye), show cAMP signaling activity in the SCC buds. (D) Live images of ERK-KTR (*Tg(eef1a1l1:erk-ktr-neongreen-neongreen)),* shown in white with blue nuclei marker, at contact stage indicate active ERK (shown in red arrows). (E) Proposed mechanisms and role that signaling receptors, Adgrg6 and Fgfr2, might play in SCC fusion failure.

Our single-cell transcriptomic atlas revealed, and in situ hybridization confirmed, that both *adgrg6* and *fgfr2* are expressed in tip cells of the developing SCC (Figure 2B and Figure S3D)(Munjal *et al*., 2026), while previous studies showed the putative Fgfr2 ligand *fgf10* is expressed in the otic vesicle(Thisse *et al*., 2004; Thisse and Thisse, 2005). Furthermore, live imaging with genetically encoded reporters revealed cAMP and ERK signaling activity in tip cells upon contact between opposing buds (Figure 2C,D; Video S3 and S4). Together, these observations led us to hypothesize that Adgrg6 and Fgfr2 regulate complementary cellular operations: Adgrg6 promotes the formation of new epithelial contacts, whereas Fgfr2 promotes the release of pre-existing contacts (Figure 2E).

### Adgrg6-cAMP and Fgfr2-ERK function as separate signaling inputs during SCC fusion

The dissimilar fusion defects caused by loss of Adgrg6 and Fgfr2 suggested that these pathways regulate separate cellular processes. However, in some contexts cAMP can activate ERK through Epac and Rap1 (Ji and Andrisani, 2005; Namkoong *et al*., 2009). We therefore tested whether Adgrg6-cAMP and Fgfr2-ERK constitute components of a common signaling cascade or function as separate signaling inputs during epithelial fusion. To test for cross-activation between the two pathways, we established conditions for their acute pharmacological activation. Treatment with forskolin and IBMX increased cAMP reporter fluorescence in SCC buds, whereas cardiac injection of Fgf10 increased ERK phosphorylation (Figure 3A-B’). However, treatment with forskolin and IBMX did not increase ERK phosphorylation, and activation of FGF signaling did not increase cAMP reporter fluorescence (Figure 3C-3D’). Together with their distinct loss-of-function phenotypes, the absence of detectable cross-activation under these conditions supports a model in which Adgrg6 and Fgfr2 provide separate regulatory inputs for epithelial fusion (Figure 3E).

**Figure 3:**
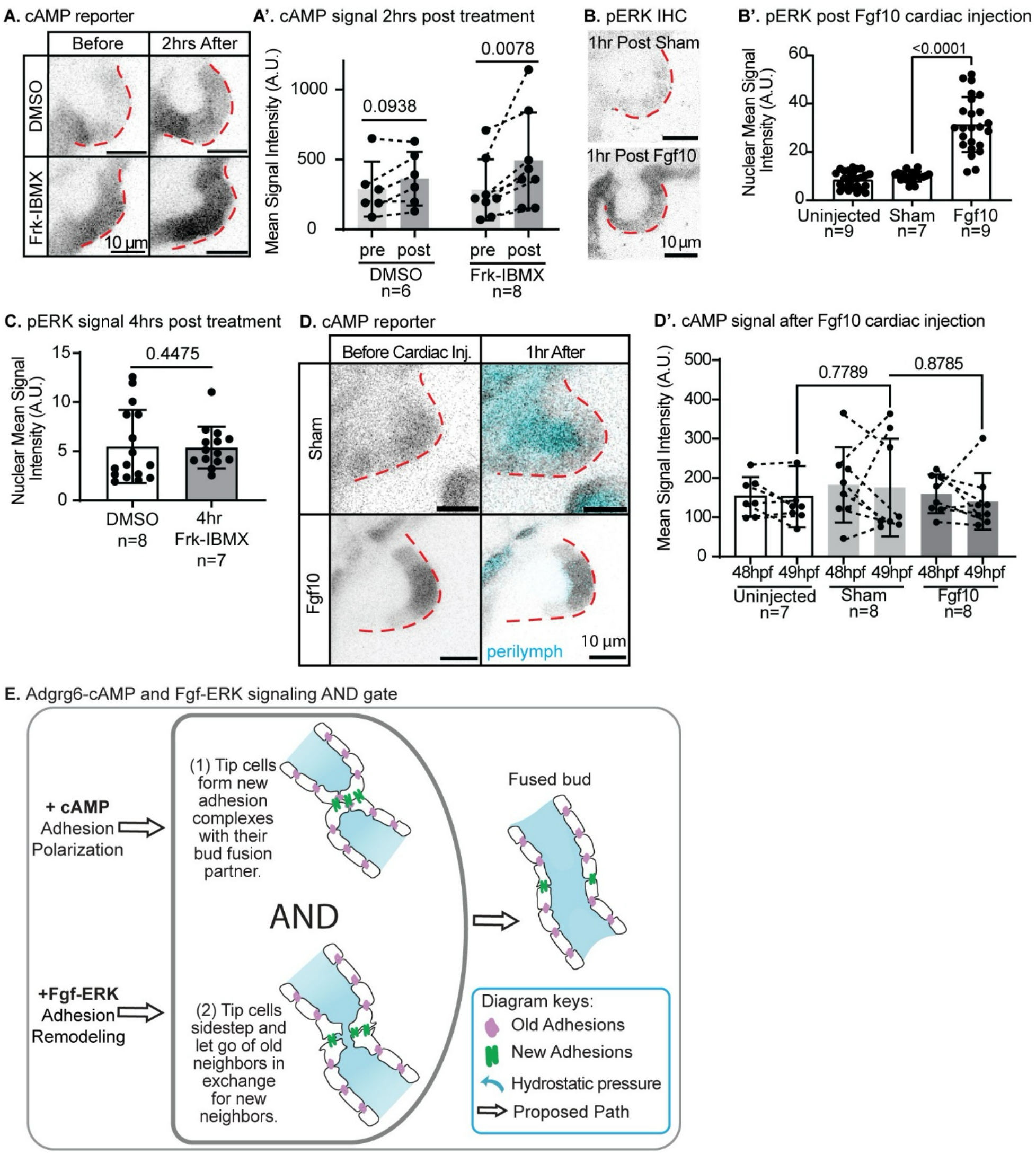
Adgrg6-cAMP and Fgf-ERK are independently regulated. (A) live-images and (A’) quantified signal of *Tg(eef1a1l1:gcAMPing-GFP-p2a;h2b-mkate2),* or cAMP sensor, embryos that were immersed in DMSO or Forskolin-IBMX (shortened to Frk-IBMX). Statistical analysis based on Wilcoxon matched-pairs test. (B) pERK immunohistochemistry 1hr post sham vs. Fgf10 cardiac injections. (C’) Quantified pERK of uninjected vs sham, p=0.2211; sham vs Fgf10 cardiac injections, ****p<0.0001. Statistical analysis based on Mann-Whitney test. (C) Quantified nuclear pERK signal of DMSO treated embryos vs 4hrs post Frk-IBMX treatment (p=0.4475). Statistical analysis based on Mann-Whitney test. (D-D’) cAMP reporter (with blue perilymph dye) signaling activity measured before and after sham and Fgf10 cardiac injections. Wilcoxon matched-pairs test of 48 hpf vs 49 hpf: uninjected p= 0.1562 sham p=0.8438, Fgf10 p= 0.312. Mann-Whitney test of 49 hpf uninjected vs 49 hpf sham p=0.7789, and 49 hpf sham vs 49 hpf Fgf10 p=0.8785. (E) Proposed signaling AND gate diagram in the context of SCC fusion.

### Adgrg6-cAMP signaling promotes apical enrichment of adhesion and actin-associated proteins

We next asked whether Adgrg6–cAMP signaling regulates the apical remodeling that accompanies the establishment of new epithelial contacts. Given that aPKC can restrict the apical localization of adhesion proteins and actin, we asked whether activation of cAMP or FGF signaling before bud contact induces premature remodeling of the apical domain(Georgiou *et al*., 2008; Morais-de-Sá, Mirouse and St Johnston, 2010; Raman *et al*., 2016). Through IHC, we found that forskolin and IBMX treatment reduced apical aPKC puncta compared to the DMSO, untreated, and Fgf10 injected embryos (Figure 4A-A’). Thus, elevation of cAMP is sufficient to induce premature loss of apical aPKC puncta.

**Figure 4:**
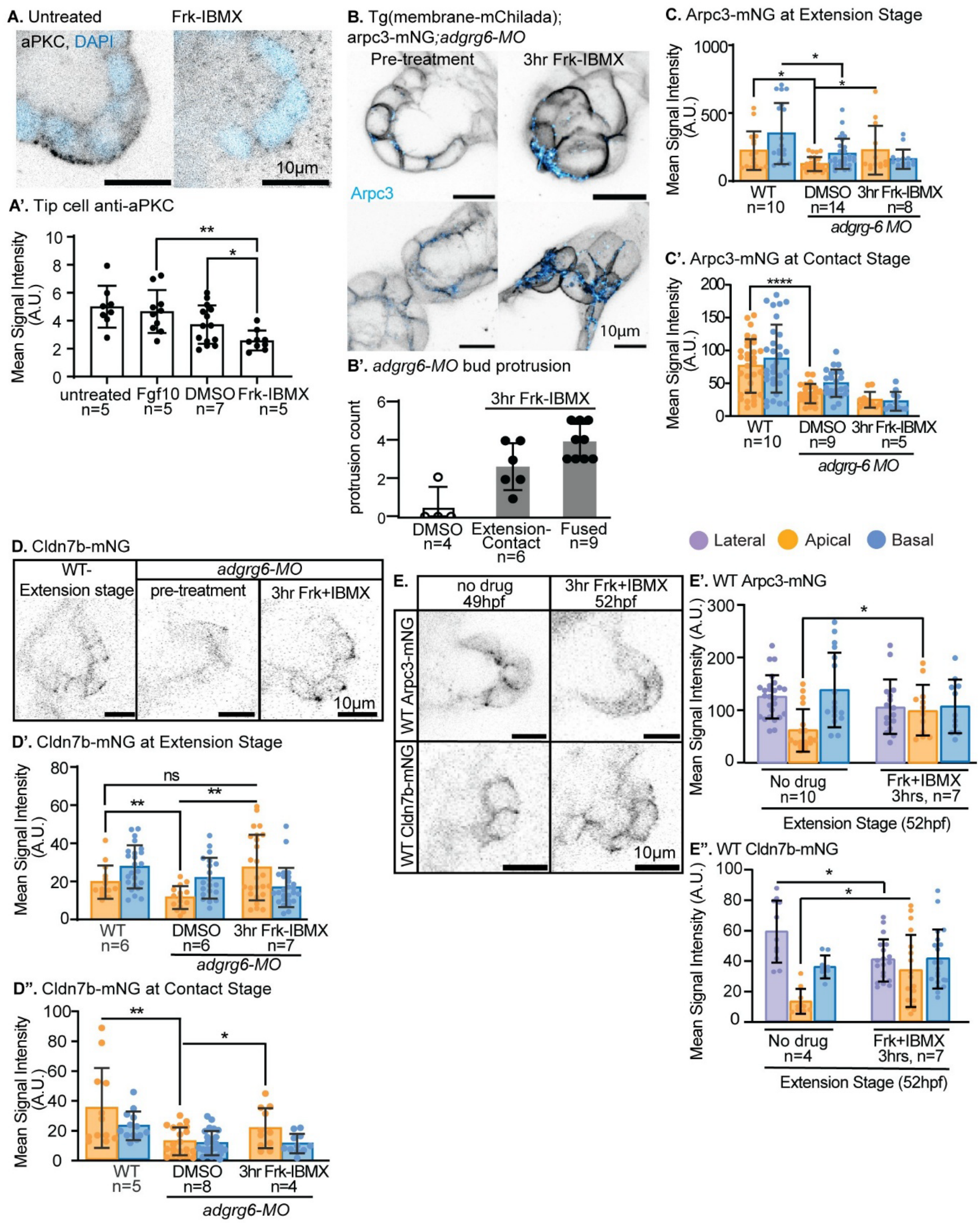
Elevated cAMP signaling promotes apical enrichment of Cldn7b and Arpc3 during SCC bud extension. (A-A’) anti-aPKC IHC staining of WT embryos that were untreated vs those that were treated with Fgf10, DMSO, or forskolin-IBMX (shortened to Frk-IBMX). (A’) Quantification of anti-aPKC apical membrane signal: untreated vs. Fgf10 p=0.6334, DMSO vs forskolin-IBMX *p=0.0387, Fgf10 vs. forskolin-IBMX **p=0.0015. (B) Live images of *Tg(eef1a1l1:2xmem-mChilada);arpc3-mNeonGreen;adgrg6*-morpholino embryos treated with Frk-IBMX. Black represents the membrane marker and blue is the Arpc3-mNG. (B’) Quantified number of membrane protrusions post Frk-IBMX treatment, per anterior bud. (C) Quantified membrane signals of Arpc3-mNG*;adgrg6*-morpholinos at extension stage; WT vs DMSO: apical membranes (*p=0.0113), basal membranes (*p=0.0187); DMSO vs Frk-IBMX apical membranes (*p=0.04), basal membranes (p=0.8667); WT vs Frk-IBMX apical membranes (p=0.9828). (C’) Quantified membrane signals of Arpc3-mNG*;adgrg6*-morpholinos at contact stage: WT vs DMSO apical membranes (****p<0.0001), DMSO vs Frk-IBMX apical membranes (p=0.0547). (D) Live images of Cldn7b-mNG*;adgrg6*-morpholino treated with Frk-IBMX. (D’) Quantified membrane signal of Cldn7b-mNG*;adgrg6*-morpholino at extension stage: WT vs DMSO apical membranes (**p=0.0079), basal membranes (p=0.0711); DMSO vs Frk-IBMX apical membranes (**p=0.0035), basal membranes (p=0.0734); WT vs Frk-IBMX apical membranes (p=0.251). (D’’) Quantified membrane signal of Cldn7b-mNG*;adgrg6*-morpholino at contact: apical membrane WT vs DMSO (p=0.046) and DMSO vs Frk-IBMX p=0.0487. (E) Representative live images of wild type *arpc3-mNG* and *cldn7b-mNG* embryos. (E’) Quantified membrane signals of WT *arpc3-mNG* treated with Frk-IBMX at extension stage; No drug vs. Frk-IBMX conditions: lateral membrane p=0.0636, apical membrane *p=0.015, basal membrane p=0.2255. (E’’) Quantified membrane signals of WT *cldn7b-mNG* treated with Frk-IBMX at extension stage; No drug vs. Frk-IBMX conditions: lateral membrane *p=0.0124, apical membrane *p=0.0116, basal membrane p=0.7286. All statistical analyses were based on Mann-Whitney tests.

The ability of cAMP agonist drugs to rescue SCC fusion in a*dgrg6* mutants and morphants suggests that Adgrg6 regulates adhesion or actin through cAMP(Seamon, Padgett and Daly, 1981; Tomes, Rossi and Moreno, 1993; Geng *et al*., 2013). We therefore asked whether the failure of *adgrg6* morphants to establish stable contacts was accompanied by defects in the apical enrichment of Cldn7b and Arpc3. Both proteins showed reduced apical and basal membrane localization in *adgrg6* morphants compared with wild-type embryos (Figure 4B, 4C-C’ and 4D-D’’’ and Figure S4A1-B1). Treatment of the morphants with forskolin and IBMX precociously increased apical enrichment of Cldn7b and Arpc3 during bud extension, which partially restored their localization to wild-type levels (Figure 4B and 4C’-4C’’). At the contact stage, however, cAMP elevation increased apical enrichment of Cldn7b but not Arpc3 (Figure 4C’, 4D’’ and Figure S4A-B1). Additionally, protrusive activity was restored in *adgrg6* morphants treated with forskolin and IBMX (Figure 4B-B’ and Figure S4C). Thus, cAMP-mediated rescue of epithelial fusion is accompanied by restoration of apical Cldn7b enrichment and protrusive activity.

To further investigate how cAMP influences adhesion and actin remodeling, we examined localization of Cldn7b and Arpc3 following treatment of wild type larvae with forskolin and IBMX during bud extension, prior to the endogenous fusion program. Live imaging of wild type *cldn7b-mNG* and *arpc3-mNG* embryos revealed that early elevation of cAMP increased apical enrichment of both Cldn7b and Arpc3 during SCC bud extension (Figure 4E-E’’). In untreated embryos, comparable apical enrichment was not observed until opposing buds contacted one another (Figure 1D and 1F). Thus, cAMP can induce apical enrichment of Cldn7b and Arpc3 independently of physical contact between buds. Moreover, this remodeling occurred without detectable changes in the expression of the ECM genes *hapln3* or *vcanb*, suggesting that it can be uncoupled from the previously described regulation of ECM gene expression (Figure S4D-E) (Geng *et al*., 2013). Thus, apical enrichment of Cldn7b and Arpc3 can be induced by cAMP independently of physical contact between opposing buds. Together, loss-of-function, rescue, and precocious activation experiments identify Adgrg6–cAMP as a regulator of the apical remodeling of adhesion and actin-associated proteins that accompanies the establishment of new epithelial contacts.

### Fgfr2 signaling generates a transient, localized increase in ERK activity during bud contact

Whereas Adgrg6–cAMP promotes the assembly of adhesion-associated proteins at newly forming contacts, the *fgfr2* mutant phenotype suggested that Fgfr2 promotes the release of existing contacts(Ciruna *et al*., 2006; Mendoza *et al*., 2011). To understand how this activity is coordinated with fusion, we determined when and where ERK, a downstream effector of Fgfr2, is activated. Live imaging of ERK-KTR revealed a transient increase in ERK activity specifically in SCC bud tip cells during contact (Figure 5A-B; Video S4). IHC for pERK independently confirmed this spatial and temporal pattern (Figure 5C-C’). This increase in pERK levels was markedly reduced in *fgfr2* mutants, identifying Fgfr2 as a regulator of localized ERK activity during SCC fusion (Figure 5D-D’). ERK activation was retained in tip cells of *adgrg6* morphants that had been in contact for an extended period without fusing, indicating that Adgrg6 is not required for ERK activation during bud contact (Figure S5A). The spatial and temporal restriction of Fgfr2-dependent ERK activity to cells undergoing neighbor exchange, combined with the fusion defect in the *fgfr2* mutant, raised the possibility that Fgfr2 signaling promotes the local disassembly of epithelial adhesions.

**Figure 5:**
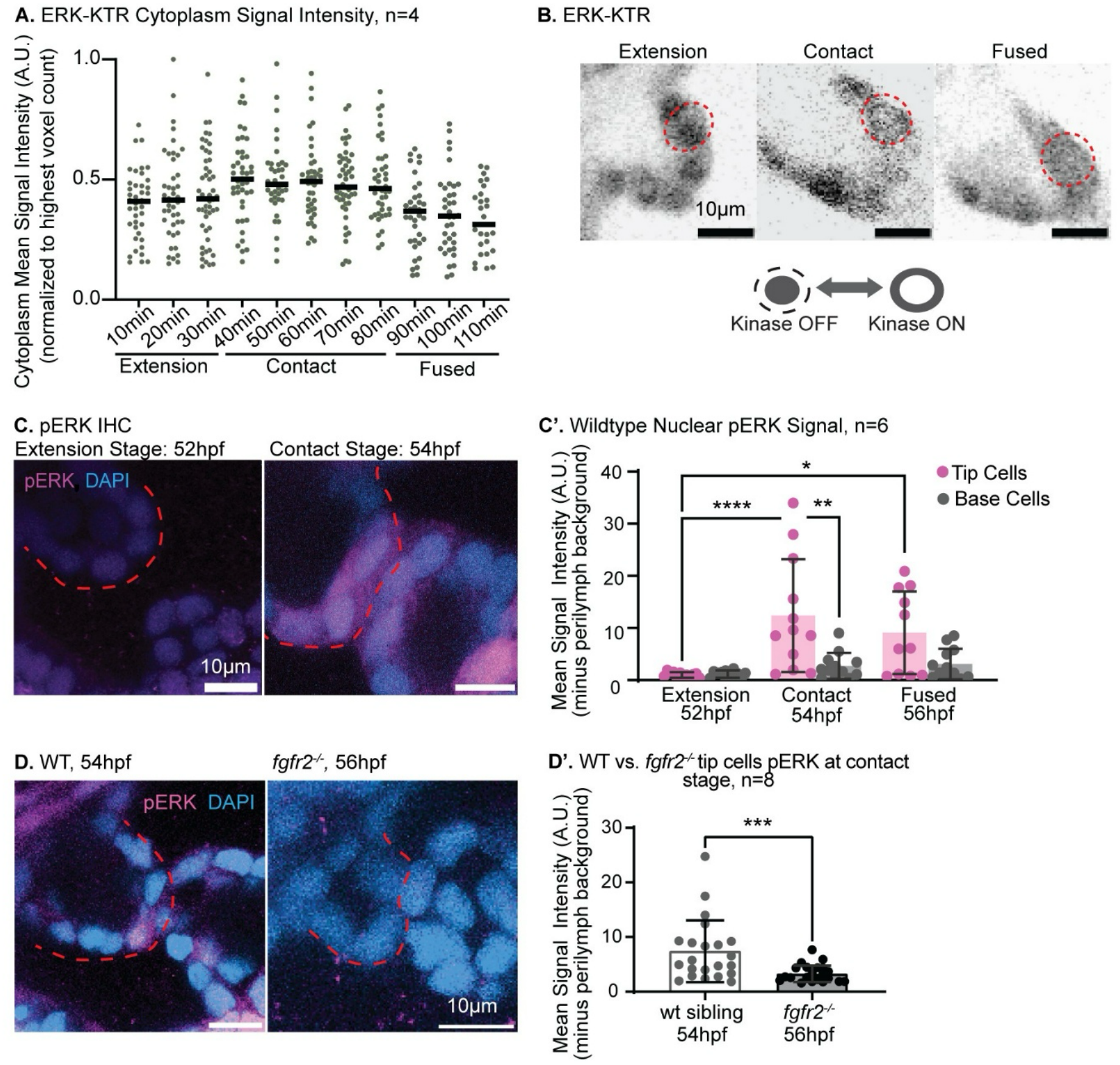
Fgfr2 regulates a transient pulse of ERK activity in SCC bud tip during fusion. (A) Quantified ERK-KTR (*Tg(eef1a1l1:erk-ktr-neongreen-neongreen)*) cytoplasm signal from extension to fused stages. (B) Still-images from an ERK-KTR time-lapse with red dashed circles following the same cell at different stages. (C) WT pERK (magenta) IHC with DAPI in blue. (C’) Quantification of nuclear pERK signal; tip cells extension vs contact ****p<0.0001, contact vs fused p=0.4134, extension vs. fused *p=0.0083; tip cells vs Base cells at contact (**p=0.0068) and fused (p=0.0688). (D-D’) IHC and quantified pERK signal of *fgfr2^-/-^* vs WT embryos at the contact stage (54hpf of WT vs 56hpf of *fgfr2^-/-^*). Statistical analysis based on Mann-Whitney tests.

### Fgfr2 signaling reduces membrane-associated Cldn7b

The inability of *fgfr2* mutant cells to release their original neighbors led us to ask whether Fgfr2 signaling promotes the removal of epithelial adhesion proteins. Fgfr2 signaling can regulate adhesion turnover during cell migration, and has been implicated in adhesion remodeling during craniofacial development(Boyer *et al*., 1997; Iseki, Wilkie and Morriss-Kay, 1999; Rice *et al*., 2004; Webb *et al*., 2004; Mendoza *et al*., 2011). To test this, we examined the effects of acute activation and inhibition of FGF signaling on the membrane abundance of endogenously tagged Cldn7b. Four hours after injection of Fgf10, *cldn7b-mNG* was significantly reduced along the apical and lateral membranes of SCC bud cells compared with sham injections (Figure 6A-A’). Conversely, inhibition of FGF receptor signaling with SU5402 increased membrane-associated Cldn7b-mNG along the lateral and apical membranes relative to DMSO-treated controls (Figure 6B-B’ and Figure S5B). Similarly, in *fgfr2* mutants, Cldn7b-mNG was more abundant at the lateral and apical membranes, whereas its basal localization was unchanged (Figure 6C-C’). Together, acute and genetic perturbations identify FGF signaling as a negative regulator of membrane-associated Cldn7b.

**Figure 6:**
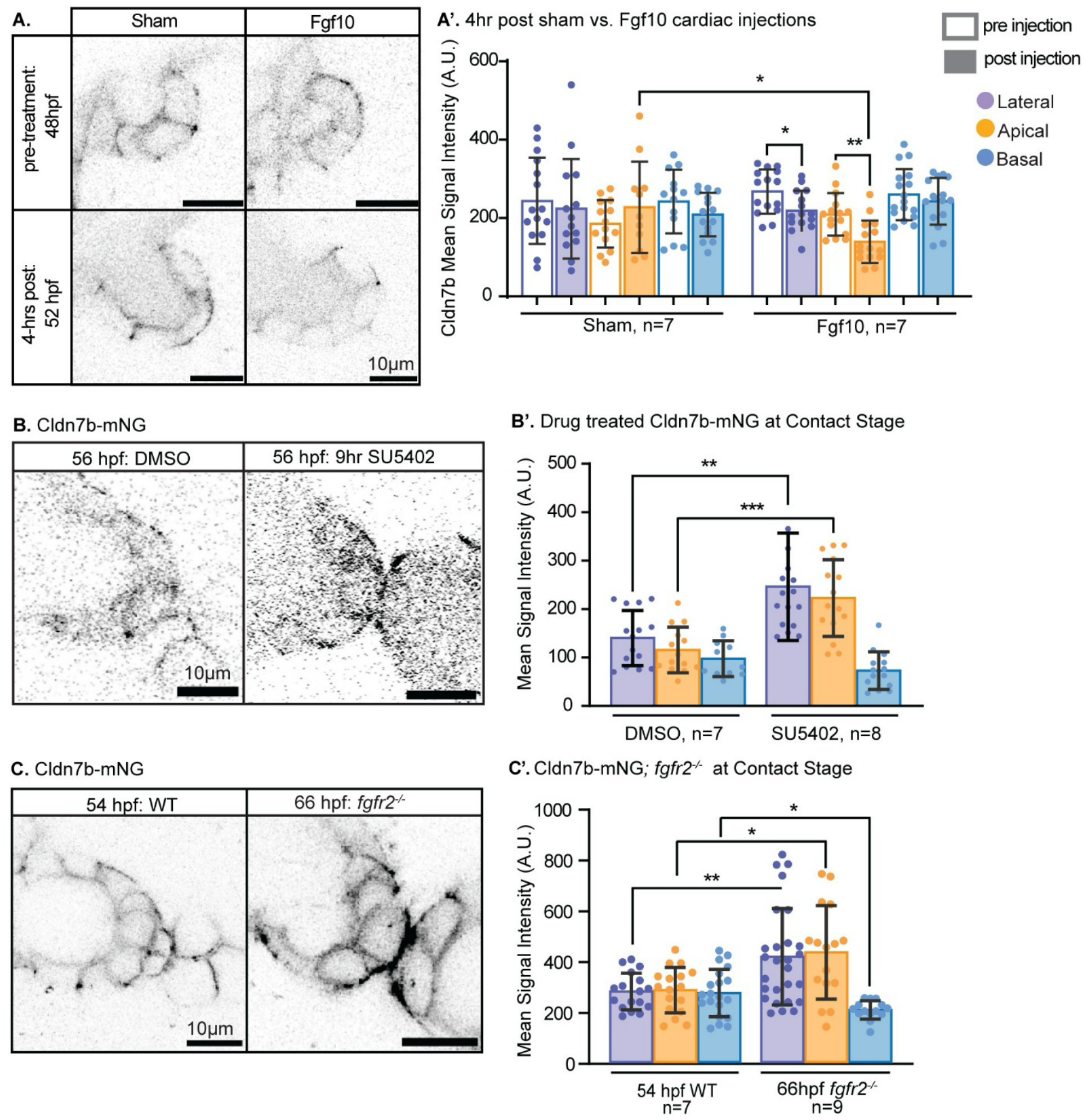
Fgfr2 activity is sufficient for early reduction of Cldn7b and necessary for natural reduction of Cldn7b during SCC fusion. (A-A’) live images and quantified membrane signal of Cldn7b-mNG before and after 4hrs post sham and Fgf10 cardiac injections; Pre vs post sham: lateral p=0.5325, apical p=4668, basal p=2737; Pre vs post Fgf10: lateral *p=0.0209, apical **p=0.002, basal p=0.8173; Sham vs. Fgf10: lateral p=0.5907, apical p=0.0414, basal p=0.1294. (B-B’) live images and quantified membrane signal of Cldn7b-mNG 9hrs post SU5402 cardiac injections and immersion, compared to 1% DMSO treatment. DMSO vs. SU5402: lateral **p=0.0015, ***apical p=0.0002, basal p=0.1201. Endolymph and perilymph background signals were subtracted from the membrane mean signal intensity values. (C) Live images of WT vs *cldn7b-mNG;fgfr2^-/-^* embryos. (C’) Quantified Cldn7b-mNG signal of lateral membrane (**p=0.0023), apical (*p=0.0102) and basal (*p=0.0397). Statistical analyses were based on Mann-Whitney tests.

## Discussion

### Epithelial fusion is a cellular connectivity problem

Epithelial fusion is often described in terms of the migration and convergence of opposing tissues, yet bringing two epithelia into contact is not sufficient to fuse them(Cote and Feldman, 2022). From a first-principles perspective, epithelial fusion is a problem of cellular connectivity: cells must assemble new adhesions while selectively disassembling existing ones. Together with coordinated cell movements, these operations enable cells to exchange neighbors and thereby transform tissue topology. Our findings reveal that these complementary operations are independently regulated, providing a striking example of how a complex morphogenetic event can be decomposed into elementary cellular operations.

### Adgrg6 controls formation of new contacts

The SCC tissue fusion defect of the *adgrg6* mutant and morphant was previously shown to be rescued by pharmacological increase of cAMP(Geng *et al*., 2013). Studies in physiology and cell culture established that a cAMP-Epac-Rap1 signaling pathway promotes junction assembly and epithelial integrity(Duffey *et al*., 1981; Fukuhara *et al*., 2005; Hoshino *et al*., 2005; Kooistra, Dubé and Bos, 2007). Our findings suggest that Adgrg6–cAMP signaling promotes the acquisition of adhesive competence at an otherwise apical epithelial surface. The accompanying loss of apical aPKC and enrichment of Cldn7b and Arpc3 suggest that the formation of new epithelial contacts involves coordinated remodeling of cell polarity, adhesion, and the actin cytoskeleton. Loss of Adgrg6 also causes failures in Schwann cells’ ability to wrap around neurons and progress to myelination states, a defect that can be rescued by treatment with forskolin(Monk *et al*., 2009, 2011). In other contexts, cAMP signaling can activate EPAC-Rap1 pathways that promote integrin-mediated adhesion and cytoskeletal remodeling, processes that are also important for Schwann cell-axon interactions and myelination(Benninger *et al*., 2007; Park and Feltri, 2011). The similarities between epithelial fusion and axonal wrapping raise the possibility that Adgrg6–cAMP signaling constitutes a reusable morphogenetic module that couples adhesion assembly to cytoskeletal remodeling.

### Fgfr2 controls release from old neighbors

Perhaps counterintuitively, epithelial fusion requires the dissolution as well as the formation of adhesions. In *fgfr2* mutants, opposing buds establish new contacts but remain tethered to their original neighbors, revealing that pre-existing adhesions can constitute a barrier to fusion. This interpretation is consistent with previous studies linking FGF signaling to adhesion remodeling during cell migration, epithelial rearrangement, and craniofacial morphogenesis(Boyer *et al*., 1997; Iseki, Wilkie and Morriss-Kay, 1999; Ciruna and Rossant, 2001; Chang *et al*., 2004; Webb *et al*., 2004; Eswarakumar *et al*., 2006; Mendoza *et al*., 2011). The transient activation of ERK in tip cells and the negative regulation of membrane-associated Cldn7b by Fgf signaling suggest a mechanism for restricting adhesion remodeling to the cells undergoing neighbor exchange. Our findings raise the possibility that the regulated release of existing neighbors is a more general, yet underappreciated, feature of epithelial fusion.

### Fgfr2 and Adgrg6 form a morphogenetic AND gate for epithelial fusion

Biological systems frequently employ Boolean logic to restrict outputs to conditions in which multiple inputs are satisfied. A classic example is the lac operon, which integrates environmental cues to promote gene expression when lactose is available and glucose is limiting(Jacob and Monod, 1961). Similar regulatory logic operates in developmental gene regulatory networks and has been exploited by synthetic biologists to engineer conditional gene expression and protein activity (Lamb *et al*., 1993; Molkentin and Olson, 1996; Streit *et al*., 2000; Wilson *et al*., 2000; Davidson *et al*., 2002; Anderson, Voigt and Arkin, 2007; Wills *et al*., 2010; Moon *et al*., 2012; Brophy and Voigt, 2014; Gao *et al*., 2018; Chen *et al*., 2020; Lajoie *et al*., 2020).

Several studies have identified regulatory architectures resembling AND gates that integrate signaling inputs or coordinate cell behaviors. Coincident activation of a receptor tyrosine kinase and a G protein-coupled receptor synergistically induces gene expression through STAT3, although each pathway alone elicits a weaker response (Waitkus *et al*., 2013). An AND gate has also been proposed for the directed migration of endothelial cells in culture, in which growth factor signaling is permissive and a local reduction in cell contacts provides directional information (Vitorino and Meyer, 2008). During zebrafish gastrulation, Nodal signaling regulates both the specification of endodermal identity and the directed migration of endodermal cells, with both activities required for their internalization(Liu, Woo and Weiner, 2018).

The morphogenetic AND gate identified here differs in its level of integration. Its output does not require that two signals converge on a common molecular effector but instead requires the coordinated execution of complementary cellular operations. The integration of the two signaling inputs can thus occur through the physical remodeling of the tissue itself.

Although the two signaling pathways operate independently, the cellular and tissue processes they regulate must be coordinated in space. This is particularly apparent in the opposing effects of the two pathways on Cldn7b. One possibility is that spatial coordination emerges from the mechanics of the tissue itself. Forces generated by the hyaluronic acid-rich extracellular matrix may simultaneously expand the area of contact between new neighbors, favoring adhesion assembly, and physically separate weakened junctions between old neighbors. Thus, while signaling pathways independently regulate elementary cellular operations, tissue mechanics may coordinate their execution in space.

Why might development employ such a regulatory architecture? Unlike changes in tissue size or shape, changes in topology are discrete events that can have profound consequences for organ function. Requiring the activation of two separately regulated pathways may restrict these transformations to appropriate locations and times while buffering against spurious activation of either pathway alone. Furthermore, independent regulation of adhesion assembly and disassembly may allow these operations to be deployed individually in other morphogenetic contexts. Such modularity may provide an evolutionary means of generating diverse morphogenetic behaviors by combining a limited repertoire of elementary cellular operations.

### From local cellular operations to global form

Mathematician René Thom emphasized that topology links local events to global biological form(Thom, 1975). Our findings suggest that such transformations can be understood by identifying the elementary cellular operations that change tissue connectivity and the signaling logic that coordinates them. Whether other topological transformations during development can be decomposed in a similar manner remains an open question. Understanding this regulatory logic may also help address a central challenge in organoid biology: how to organize the appropriate constituent cells of an organ into a reproducible architecture. The striking variability in the topology of neuroepithelial organoids illustrates this challenge(Ishihara *et al*., 2023). Just as understanding the regulatory logic of gene expression has enabled the engineering of cellular states, understanding the regulatory logic of morphogenesis may enable the engineering of organ architecture for function.

### Limitations of this study

We do not yet know the direct effectors downstream of Adgrg6-cAMP and Fgfr2-Erk that remodel and repolarize adhesion complexes. It also remains unclear whether Cldn7b is a direct functional target or a reporter of broader adhesion remodeling. Surprisingly, Cdh1 localization remained unchanged during tissue fusion, raising the possibility that its adhesive activity is regulated independently of its localization, potentially through reduced extracellular Ca^2+^ availability upon exposure to endolymph. Finally, whether similar signaling logic governs other fusion events such as neural tube closure, optic fissure fusion, splitting of the foregut into the trachea and esophagus, or palate fusion remains to be determined. Testing these possibilities will reveal whether the morphogenetic AND gate system identified here represents a general principle of epithelial fusion.

## Resource Availability

Ian Swinburne is the Lead Contact and can be reached at regarding resource requests. All unique/stable reagents generated in this study are available from the lead contact. Zebrafish lines will be deposited in ZIRC, plasmids will be deposited in Addgene. Imaging data will be deposited in the BioImage Archive at EMBL-EBI.

## Acknowledgements

We thank members of the Swinburne Lab and members of the UC Berkeley Developmental and Regenerative Biology community for discussions and feedback. We would like to thank our undergaduate researchers Joyce Wang and Ryn Heine; our fish facility staff, Tyley Mentley, Frances Marie Campbell, Lindsey Arenson, and the rest of the Aquatics Facility Team for zebrafish care at UC Berkeley. We thank Jeff Mumm, James Thierer, and David Grunwald for sharing genome editing protocols. We thank Tony Tsai, David Tobin, Holger Knaut, Michel Bagnat and Daniel Levic for sharing zebrafish lines. We also thank our lab members, Maria Torres-Colón and Emmett Chan, and colleagues, Drs Richard Harland, David Bilder, and Lin He, for their feedback on manuscript preperation. I.A.S. and J.D.R. are supported by NIH grant R01 DC021710. E.B. is supported by the HHMI (awarded to E.B.). C.H., R.M.C., M.N.M., D.Q.M., and S.U. are supported in part by the Chan Zuckerberg Biohub, Sloan Foundation grant G-2022-19390 (awarded to S.U.). S.U. was partially supported by Lawrence Berkeley National Laboratory’s LDRD program 7647437 and 7721359 (awarded to S.U.). S.U. was funded by the Chan Zuckerberg Initiative Imaging Scientist program 2019-198142 and 2021-244163. E.B. is an HHMI Investigator. S.U. is a Chan Zuckerberg Biohub -San Francisco Investigator.

## Author contributions

Conceptualization, J.D.R. and I.A.S.; investigation, J.D.R., C.S., I.S.A., N.S.D., S.B.S., S.E.W., E.H., E.S.B., E.H., N.H., C.R.S., C.N.H., R.M.C., M.N.M., D.Q.M., I.A.S.; methodology, J.D.R., C.S., I.S.A., N.S.D., S.B.S., S.E.W., E.H., E.S.B., E.H., N.H., C.R.S., C.N.H., R.M.C., M.N.M., D.Q.M., I.A.S.; resources, J.D.R., C.S., I.S.A., N.S.D., S.B.S., S.E.W., E.H., E.S.B., E.H., N.H., C.R.S., C.N.H., R.M.C., M.N.M., D.Q.M., I.A.S.; analysis J.D.R., I.A.S.; visualization J.D.R.; supervision, I.A.S.; funding acquisition, E.B., S.U., I.A.S.; writing original draft, J.D.R., I.A.S.; writing, reviewing and editing, J.D.R., C.S., R.M.C., D.Q.M., I.A.S. All authors read and approved the final manuscript.

## Supplementary Figures

**Figure S1.**
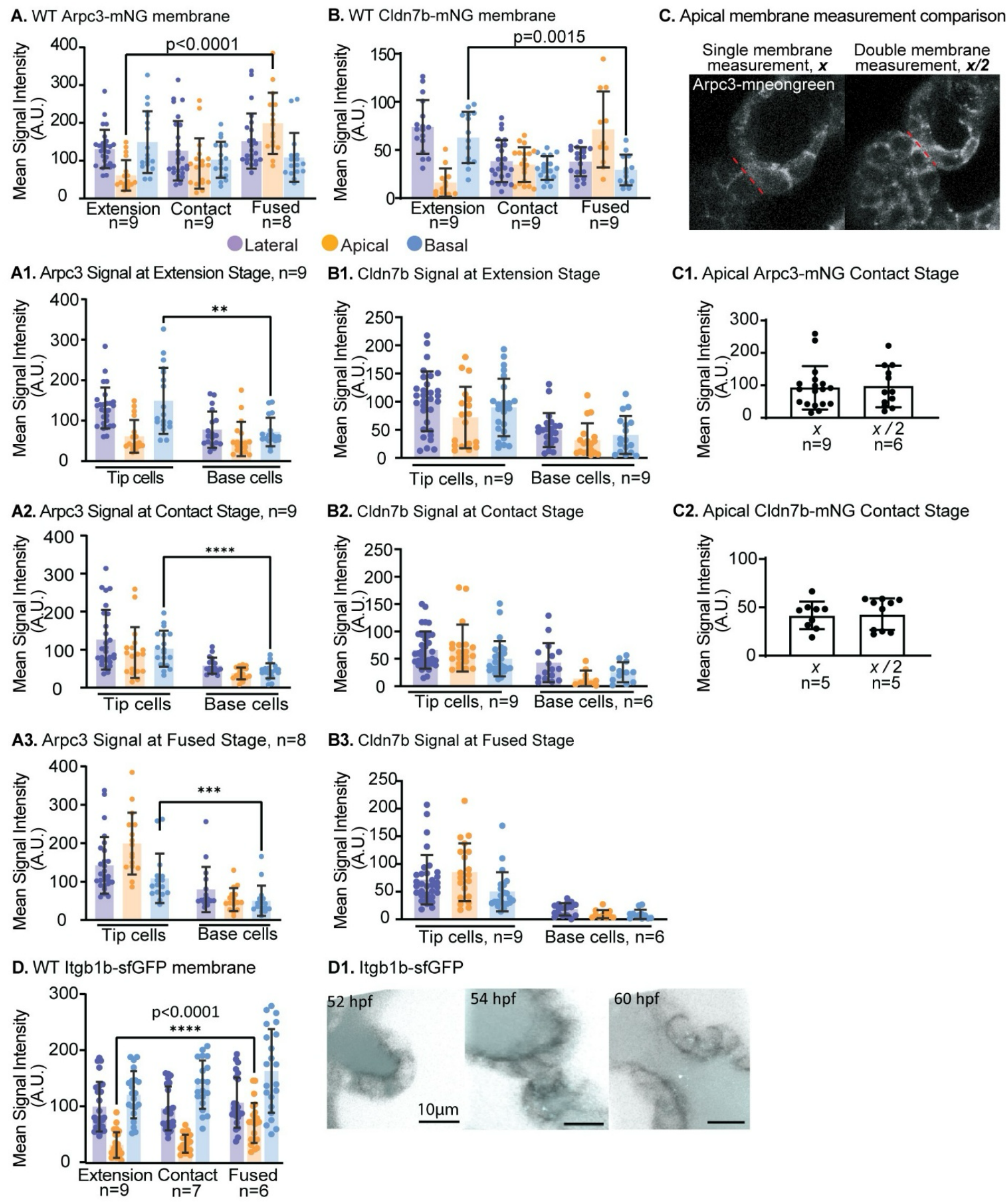
related to Figure 1. Quantification of membrane signals in lateral, apical, and basal membrane, minus the endolymph background. MSI--mean signal intensity (A) *arpc3-mNG* membrane signals of tip cells. (A1-A3) *arpc3-mNG* signals of tip cells vs. base cells at (A1) extension stage, (A2) contact stage, and (A3) fused stage. (B) *cldn7b-mNG* membrane signals of tip cells. (B1-B3) cldn7b-mNG signals of tip cells vs. base cells at (B1) extension stage, (B2) contact stage, and (B3) fused stage. (C) Comparison of membrane signal measurements in buds at the contact stage with line trace of single membrane vs double membrane. (D-D1) *itg1b-sfGFP* at extension n=9, contact n=7, fused n=6; apical membrane at extension vs fused stage ****p<0.0001, other comparisons were not statistically significant. Membrane signals were measured via line tracing of max intensity projection of 3µm. Statistical analyses were done with Mann-Whitney tests. Graph color scheme: lavender--basal, apricot--apical, blue--basal (shown in this order).

**Figure S2.**
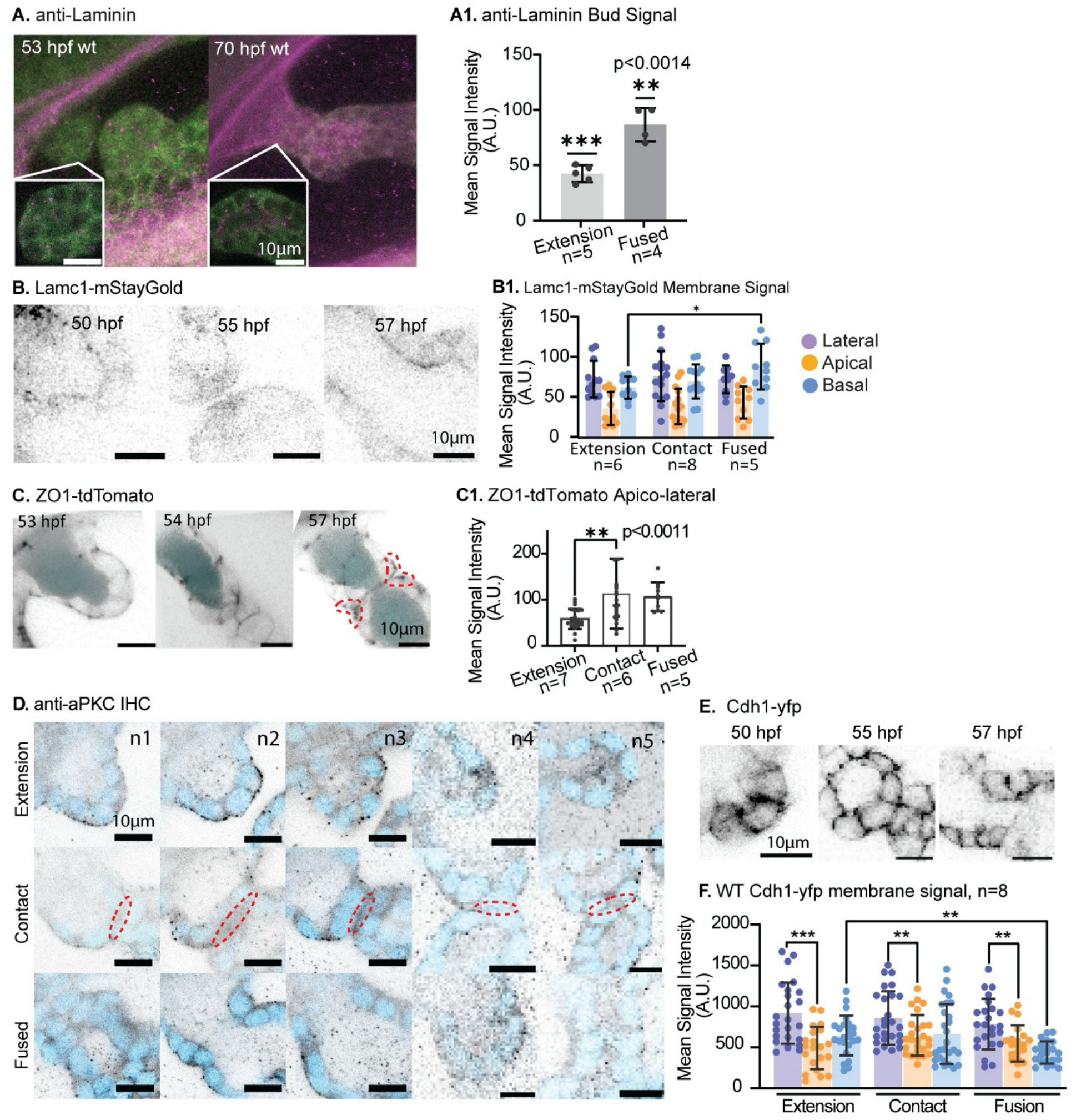
related to Figure 1. (A-A1) Laminin immunohistochemistry (IHC) (magenta-laminin, green-membrane) and quantification of laminin signal in the SCC buds. Statistical analysis based on one-sample T-test. (B-B1) Representative stills from live imaging of *lamc1-mStaygold* show increased laminin basal membrane localization post fusion stage. Basal membrane at extension vs. fused *p=0.0433 and apical membrane at extension vs. fused p=0.6461, Mann-Whitney test. (C-C1) Zo1 live images show higher apical-lateral membrane localization at contact to fused stage, with their localization concentrated at the outer ring of the fusion interface (red dashed outline). Statistical analysis based on Mann-Whitney test. (D) aPKC IHC (with blue dapi) at extension, contact, and fused stages, showing lack of aPKC puncta at the direct contact sites (red dashed circles), n=5. (E-F) Live-image and quantified membrane signal of Cdh1-YFP; Apical vs basal: extension p=0.0365, contact p=0.6303, fused p=0.0905; Lateral vs apical: extension ***p=0.0001, contact **p=0.01, fused **p=0.006; Extension vs contact: lateral p=0.627, apical p=0.063; Basal extension vs fusion *p=0.0012. Statistical analysis based on Mann-Whitney tests.

**Figure S3.**
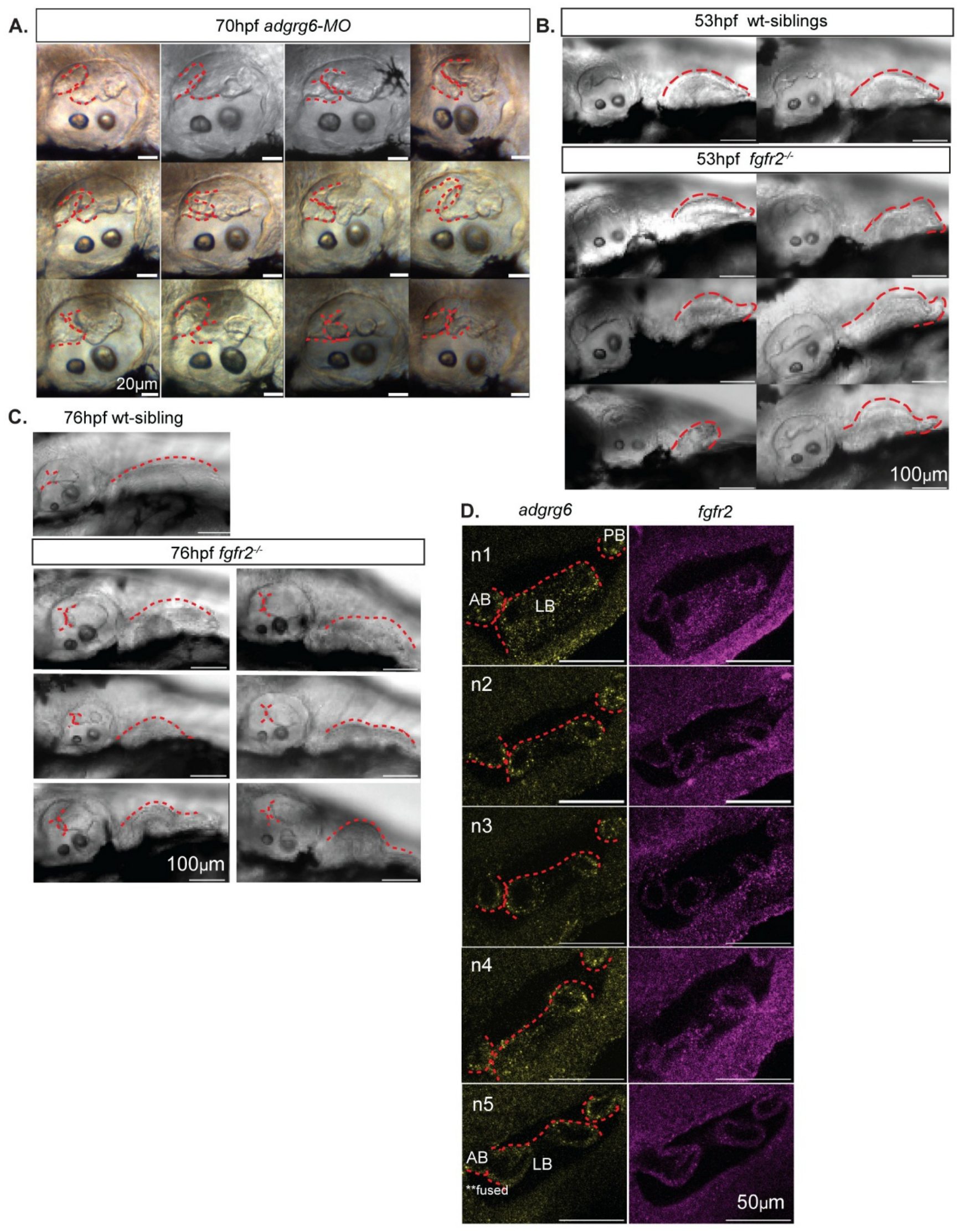
related to Figure 2. (A) Brightfield images of adgrg6-MO at 70 hpf show long, overgrown SCC buds. Red dashes outline the unfused anterior and lateral buds. (B-C) Brightfield images of (genotyped) homozygous *fgfr2^-/-^* show a bent pectoral fin phenotype at 53 hpf with wider and pressed anterior-lateral SCC buds at 76 hpf (red dashes outline the pectoral fin and unfused anterior and lateral buds). (D) Hybridization chain reaction stains for *fgfr2, fgf10*, and *adgrg6* transcripts.

**Figure S4.**
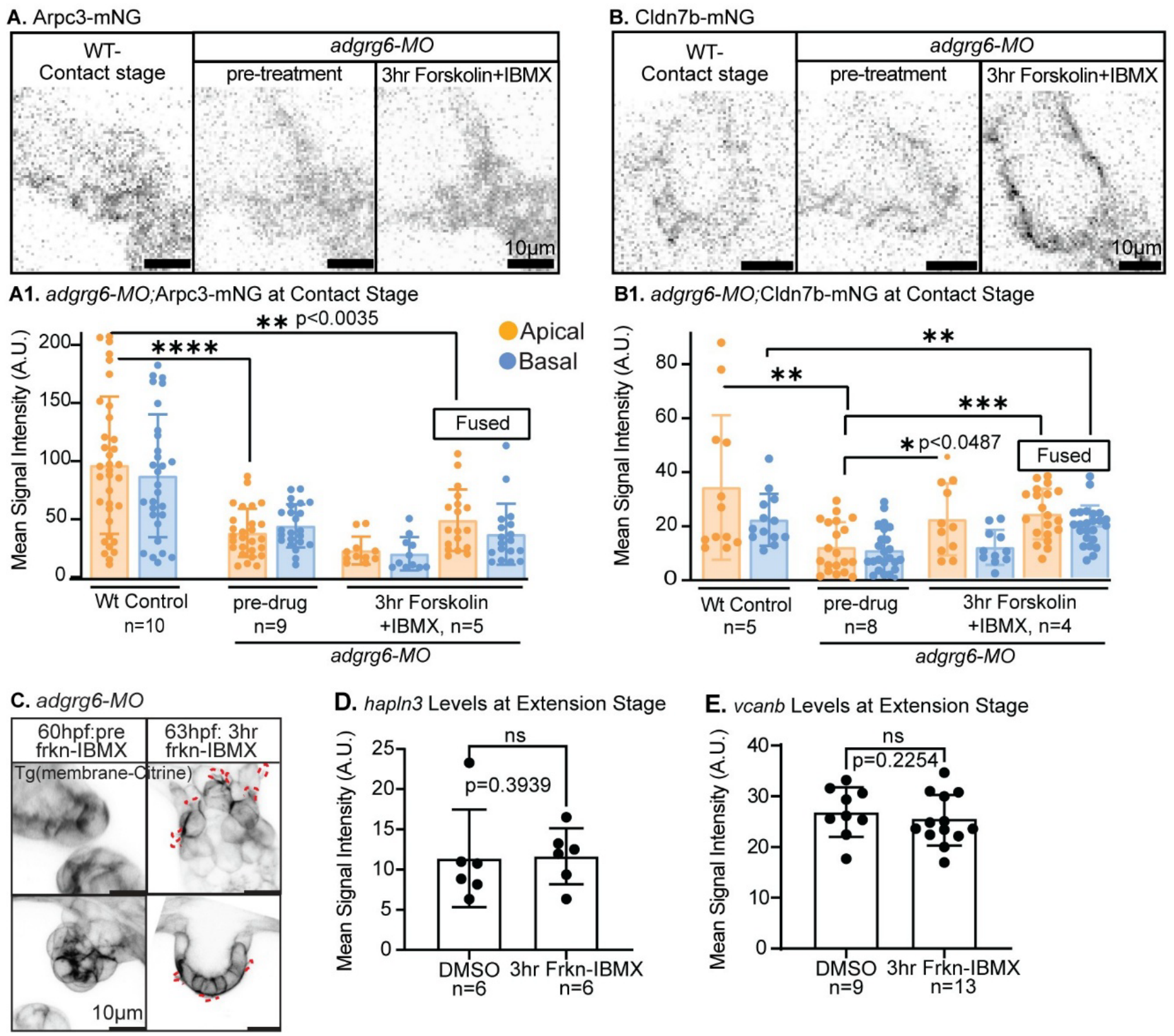
related to Figure 4. Live-images of (A) Arpc3-mNG*;adgrg6*-morpholino and (B) Cldn7b-mNG*;adgrg6*-morpholino before and after 3hr forskolin-IBMX drug treatments and their (A1, B1) quantified membrane signals. (C) Live images of *Tg(membrane-citrine;adgrg6-morpholino* embryos. (D,E) Line trace and nuclear mean signal intensity measurements of SCC bud tip cells that are HCR stained for *hapln3* and *vcanb*. Statistical analyses were based on Mann-Whitney tests.

**Figure S5.**
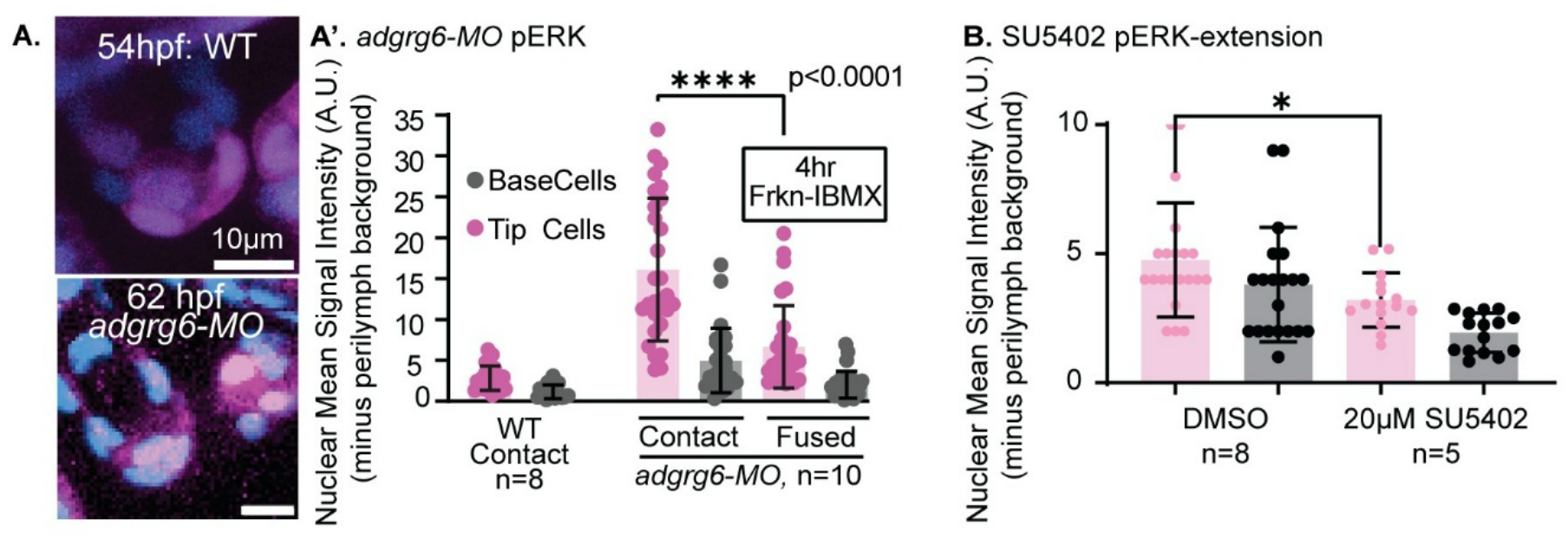
related to Figure 5 and 6. (A) pERK levels before and after forskolin-IBMX treatment of *adgrg6-MO* embryos. (B) pERK nuclear signal quantification of embryos treated with SU5402; Tip cells DMSO vs SU5402 *p=0.0427. Statistical Analysis based on Mann-Whitney tests.

**Video S1 related to Figure 1**.

Time-lapse imaging of anterior-lateral and posterior-lateral semicircular canal bud fusion in wild type embryo carrying *Tg(eef1a1l1:2xmem-mStayGold)*. *eef1a1l1*is a ubiquitously and highly expressed promoter that is present across zebrafish cell types and developmental stages. Imaging began at the beginning of the anterior-lateral bud’s contact stage and posterior-lateral bud’s extension stage (developmental stage of 53hpf at 28.5°C). Z-stacks were acquired every 5 minutes, for 9hrs and 25 minutes, until the posterior-lateral bud’s fusion (developmental stage of 61hpf at 28.5°C).

**Video S2 related to Figure 1**.

Time-lapse imaging of anterior-lateral and posterior-lateral semicircular canal bud fusion in wild type genome edited embryos, *TgKI(arpc3-mNeonGreen).* Arpc3-mNeonGreen labels nucleated branched actin networks. Imaging began when the anterior-lateral buds are fused and posterior-lateral buds are at extension stage (at 57hpf in 28.5°C). Z-stacks were acquired every 5 minutes, until the posterior-lateral buds’ fused at 63hpf. Imaging lasted 6 hrs.

**Video S3 related to Figure 2**.

Time-lapse imaging of anterior-lateral semicircular canal buds in wild-type embryo carrying *Tg(eef1a1l1:gcAMPing-GFP-p2a;h2b-mkate2).* GcAMPing is a cAMP sensor and H2B is a chromatin and nuclear marker (H2B marker is excluded in the video). Imaging began at the beginning of the anterior-lateral bud’s contact stage (developmental stage of 54hpf at 28.5°C). Z-Stacks were acquired every 15 minutes, until the buds fused at 69hpf, lasting for 15hrs.

**Video S4 related to Figure 2**.

Time-lapse imaging of anterior-lateral and posterior-lateral semicircular canal bud fusion in wild type embryo carrying *Tg(eef1a1l1:erk-ktr-neongreen-neongreen).* ERK-KTR is a reporter for ERK signaling by shuttling the active kinase of interest from the nucleus to the cytoplasm, and vice versa when it is inactive. Imaging began at the beginning of the anterior-lateral bud’s contact stage and posterior-lateral bud’s extension stage (developmental stage of 53hpf at 28.5°C). Z-stacks were acquired every 10 minutes, for 6hrs and 20 minutes, until the posterior-lateral bud’s fusion (developmental stage of 60hpf at 28.5°C).

**Text S1.**

Sequences of transgenic genes and homology arms used for gene editing.

**Table S1.**

Sequences of PCR primers used for identifying mutant and genome edited fish and embryos.

## STAR Methods

### Key resources table

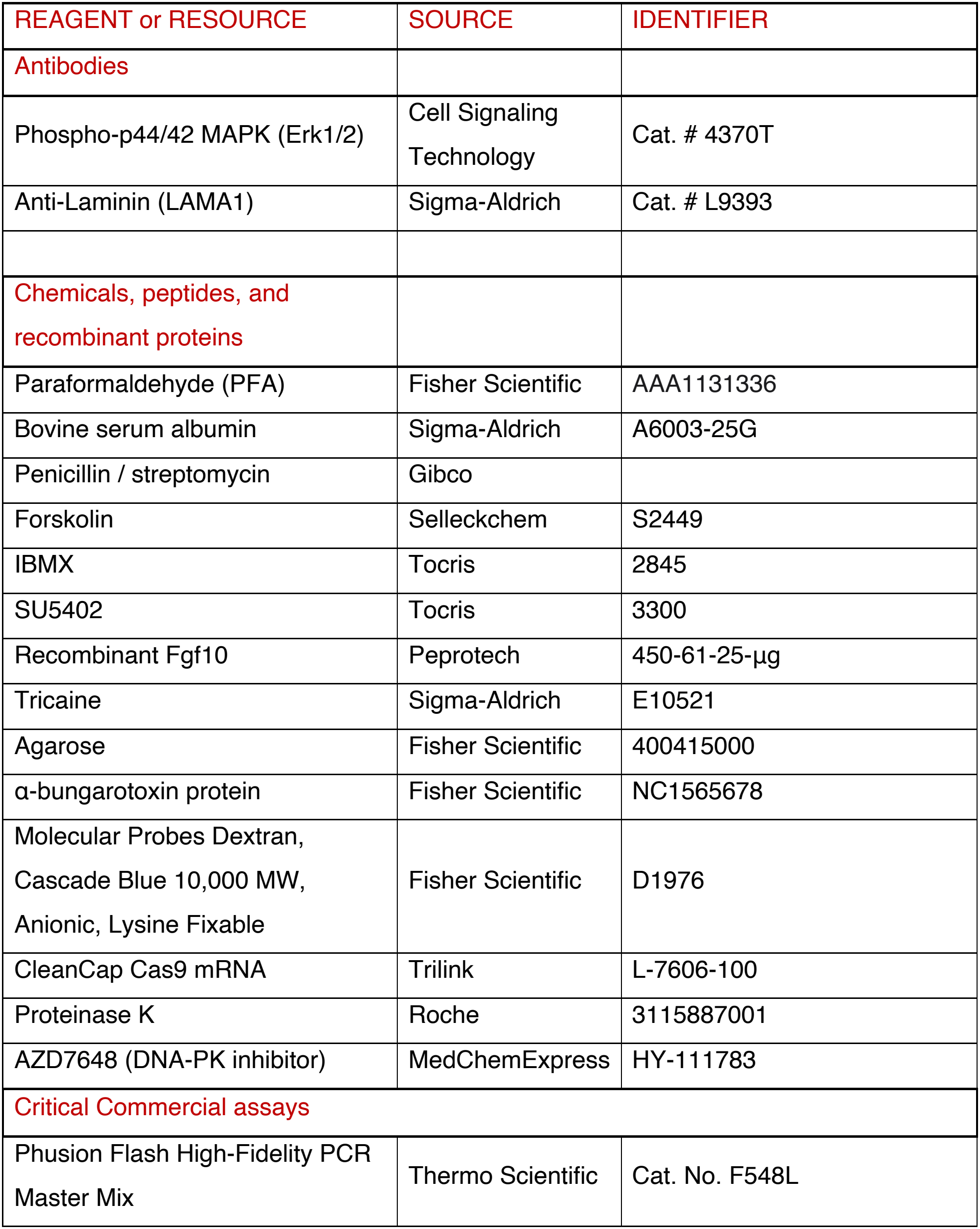
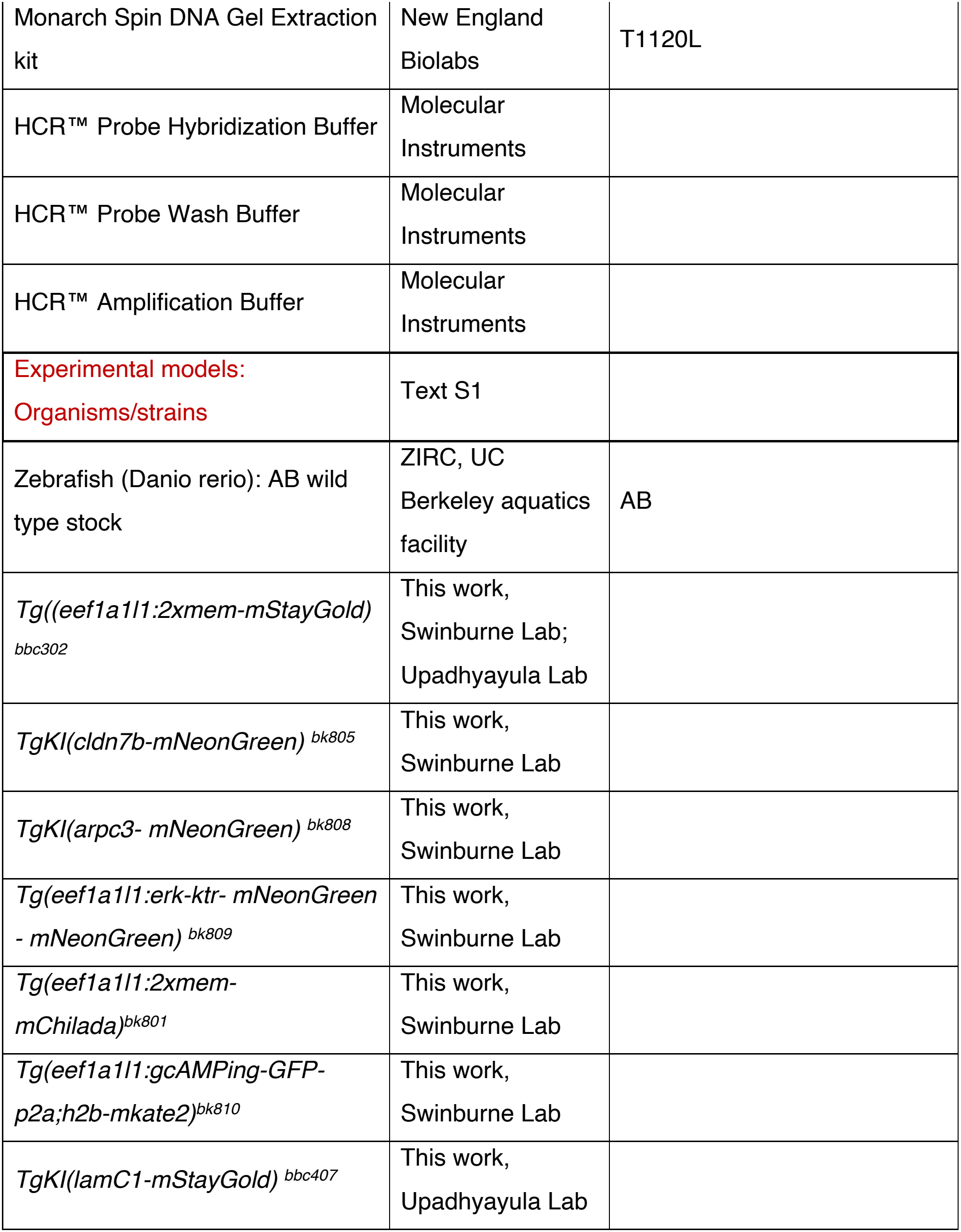
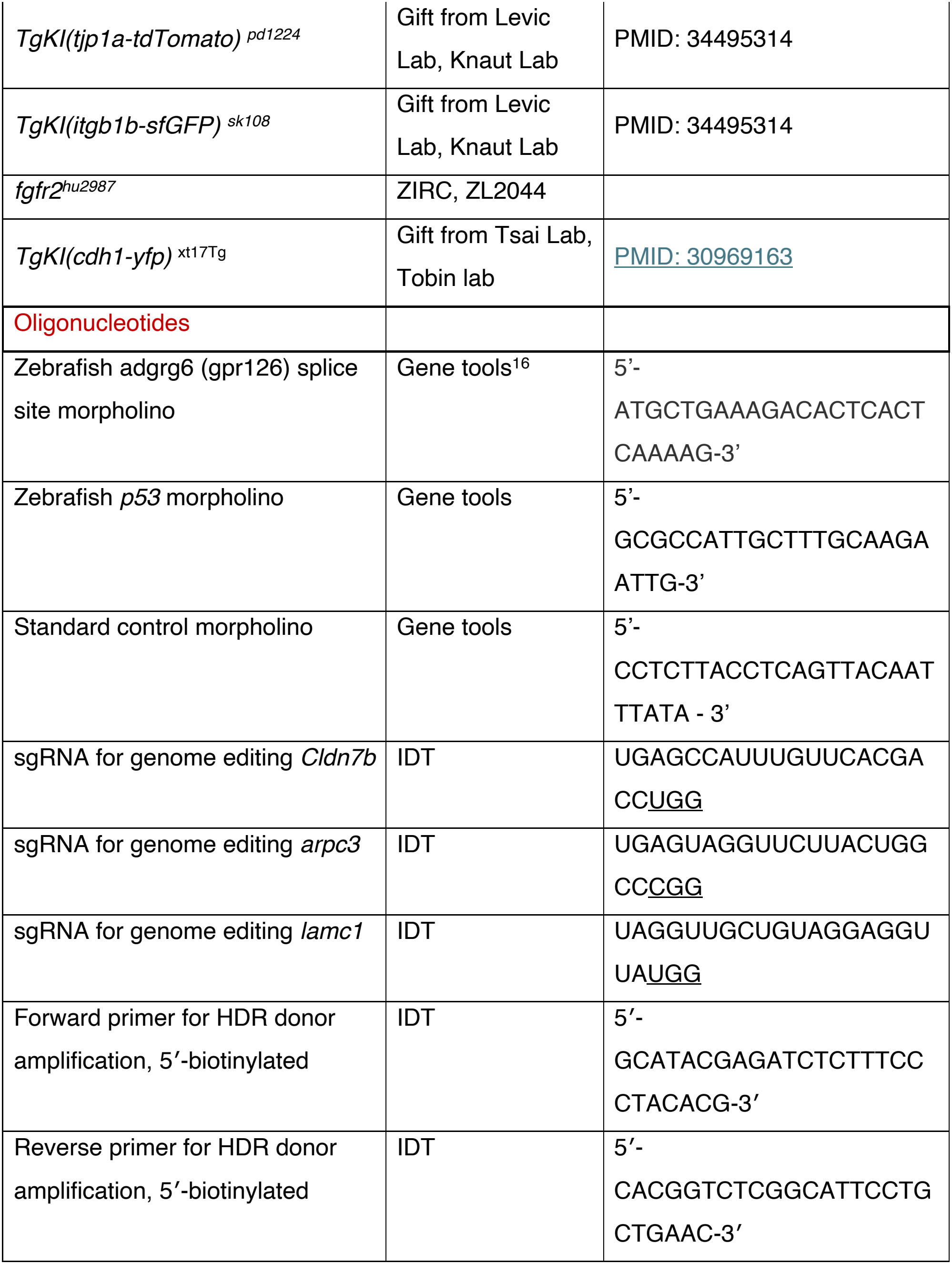
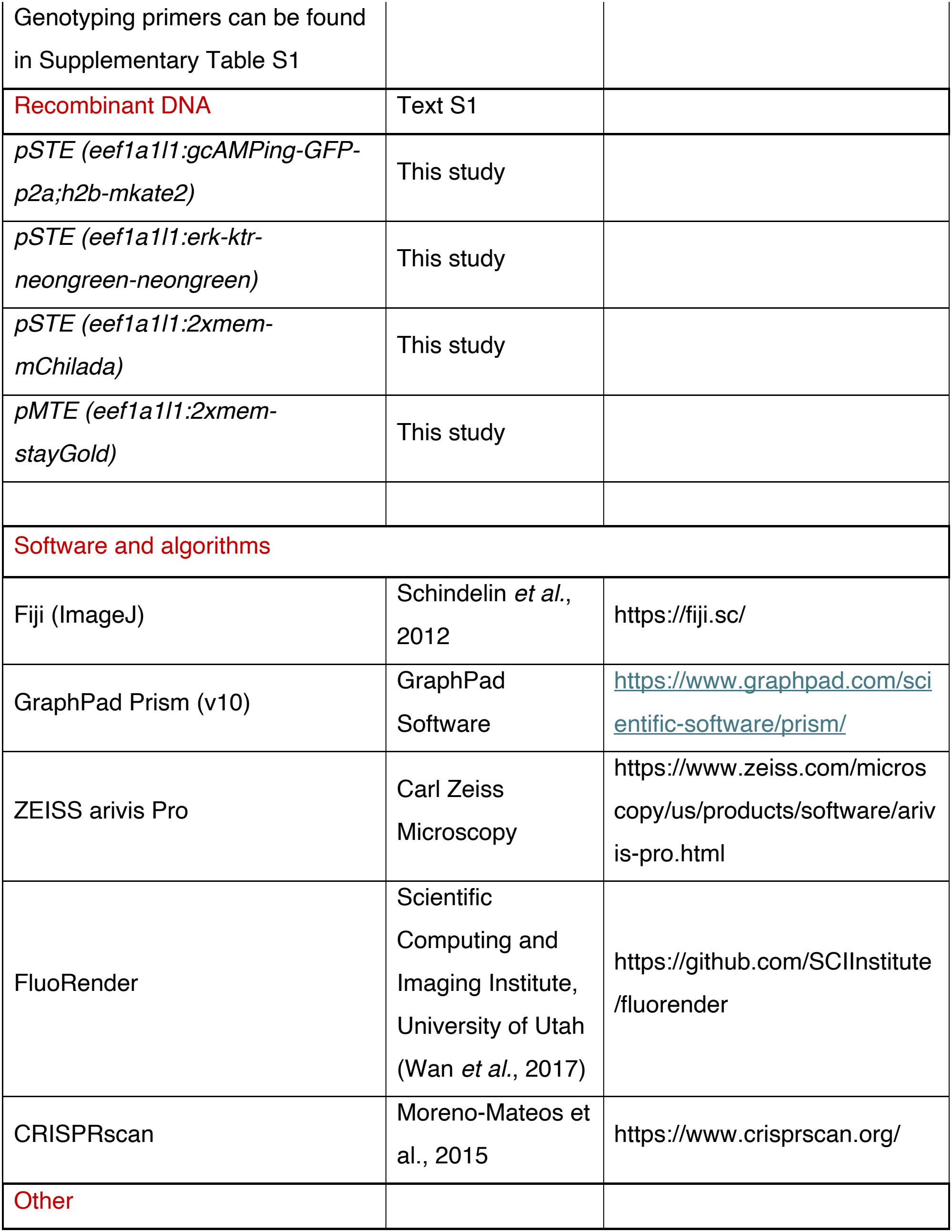
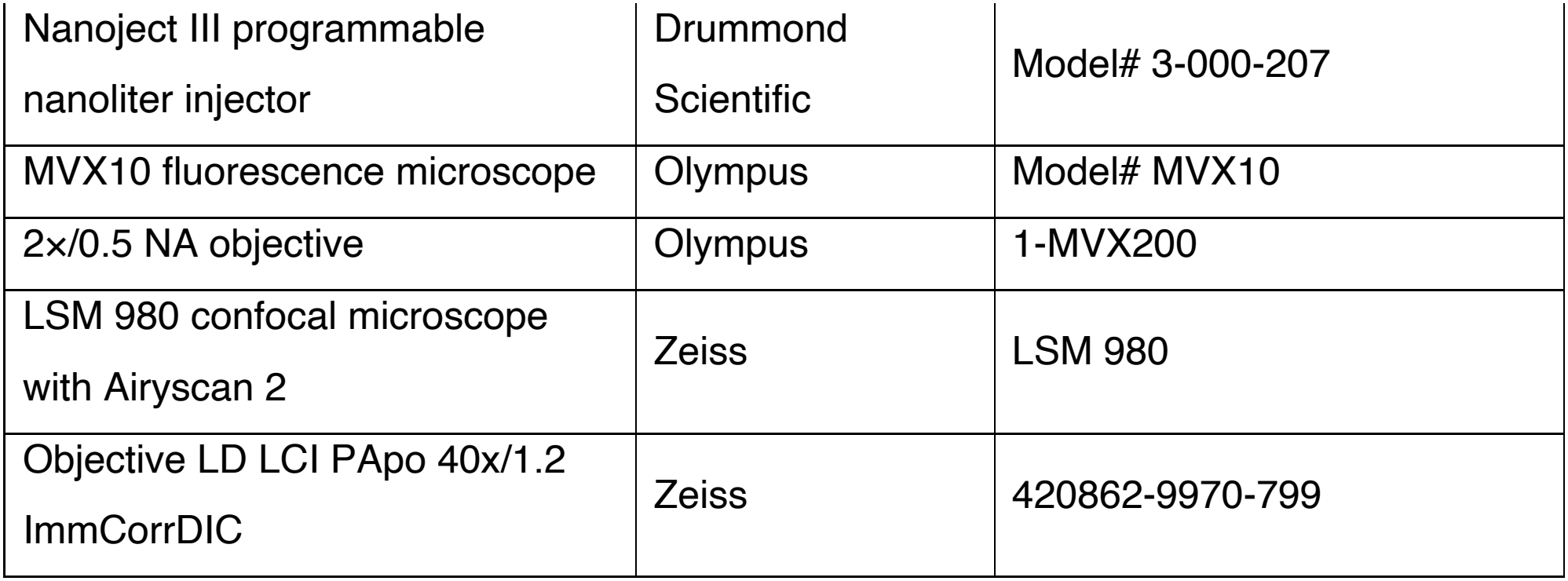

### 1. Experimental model and subject details

#### Zebrafish husbandry

All zebrafish experiments were approved and conducted in compliance with UC Berkeley Institutional Animal Care and Use Committee (IACUC) protocol AUP-2020-10-13737-2. Zebrafish were raised and housed at 28.5°C on a 14 hour light, 10 hour dark cycle according to standard procedures(Westerfield, 2007). Zebrafish embryos were cultured in Danieau buffer without methylene blue (17.4 mM NaCl, 0.21 mM KCl, 0.12mM MgSO4, 0.18mM Ca(NO3)2, 1.5 mM HEPES, pH 7.6) until 6 days old in 100 mm petri dishes with a maximum of 80 embryos. All experiments were performed on zebrafish between 48 and 76 hours post fertilization, developmental stages at which sex cannot be determined. Embryos and larvae of the appropriate genotype were randomly assigned to experimental groups.

To study specific developmental time points, embryos were shifted 2.5°C either up or down up or down from 28.5°C for experiments. The incubation period in the shifted temperature was calculated using the equation *H*_*T*_ = *h*/(0.0675*T* − 0.92375), where *H*_T_ = hours of development at temperature *T* (°C), and *h* hours of development to reach the stage at 28.5 °C (Kimmel *et al*., 1995).

### 2. Method details

All injections were performed using the Drummond Nanoject III (Model#3-000-207).

For transgenesis, embryos of AB wild types were injected with tol2 RNA (up to 40pg) and plasmid (up to 60pg) at one cell stage.

#### Genome editing of *arpc3* and *cldn7b*

To generate endogenously tagged alleles of *arpc3* and *cldn7b*, genomic fragments spanning the stop codons of each gene were amplified from genomic DNA isolated from the AB wild-type zebrafish population maintained at UC Berkeley. The 2.7 kb *arpc3* fragment contained sequences from which 1 kb upstream and 673 bp downstream of the stop codon were used as homology arms for homology-directed repair (HDR). The 1.4 kb *cldn7b* fragment contained 951 bp upstream and 446 bp downstream of the stop codon, which served as homology arms. Both fragments were sequenced to verify the integrity of the guide RNA target sites.

Guide RNA target sequences were identified using CRISPRscan (Moreno-Mateos *et al*., 2015) (see sequences in key resources table) and guide RNAs were synthesized by IDT. The PAM sequence in the *cldn7b* donor was mutated to prevent Cas9-mediated cleavage of the donor. No such modification was necessary for the *arpc3* donor, as insertion of the tag disrupted the guide RNA target sequence spanning the stop codon.

The mNeonGreen coding sequence was designed and synthesized to minimize predicted splice donor and acceptor sites without altering the encoded protein (Wang and Marín, 2006). A linker and the mNeonGreen coding sequence were inserted immediately upstream of the endogenous stop codon of each gene by isothermal assembly (Gibson *et al*., 2009; Rabe and Cepko, 2020). The plasmid backbone used to construct the donors contained flanking sequences adapted from the inDrops single-cell transcriptome library preparation protocol (Klein *et al*., 2015), which facilitated both isothermal assembly and efficient PCR amplification of the donor (5′-GCATACGAGATCTCTTTCCCTACACG-3′ and 5′-CACGGTCTCGGCATTCCTGCTGAAC-3′). Linear HDR donors were amplified using 5′-biotinylated primers to minimize donor concatemerization following injection(Gutierrez-Triana *et al*., 2018).

Embryos at the one- to four-cell stage were injected with 2 nL of a solution containing 5 µM guide RNA (IDT), 50 ng/µL CleanCap Cas9 mRNA (TriLink), 25 ng/ul biotinylated PCR donor, 100 mM KCl, 0.1% phenol red, 0.1 mM EDTA, and 1 mM Tris (pH 7.5). Approximately 3,000 embryos were injected by three to five investigators. Healthy embryos exhibiting widespread mNeonGreen fluorescence were selected and raised to adulthood. At two to three months of age, fish were screened for germline transmission. Fluorescent progenies were used to establish stable lines after correct integration of the mNeonGreen sequence at the targeted loci was confirmed by PCR.

#### Genome editing of *lamc1*

To generate endogenously tagged alleles of *lamc1*, we adapted a cloning-free protocol from Jeff Mumm and James Thierer (Johns Hopkins University) to generate a 5’-biotinylated linear HDR donor. We amplified a codon-optimized mStayGold sequence (iCodon) that was designed to minimize predicted splice donor and acceptor sites without altering the encoded protein(Wang and Marín, 2006). A 42bp 4xGGGS linker was included at the N-terminus of the mStayGold sequence. We designed two 5’-biotinlyated ultramers (IDT) that included 60bp of homology to the C-terminus of lamc1. We included three Phosphorothioat (PS) DNA bond modifications in each ultramer to prevent nuclease degradation of the HDR product(Yoo, 2004). The HDR donor was PCR amplified using Phusion master mix (NEB) (5’ -/5Biosg/a*a*c*gacatcaagaacactctgcccgagggctgctttaacacgccgtctctagagcggccaGGAGGAGGCTCCGGTGG-3’ and 5’-/5Biosg/a*g*t*gtaaggcagacgtagcgctgtggattggaggttaggttaggttgctgtaggaggttaCAAGTGAGCCTCCAGGGTTT-3’). The amplicon was visualized on via gel electrophoresis, and then the remainder of the PCR product was pooled and column purified (Monarch Spin PCR & DNA Clean Up kit, NEB), eluted in ddH2O and resuspended at a final concentration of 150 ng / µl.

Embryos at the one-cell stage were injected with 2 nL of a solution containing 6 µM guide RNA (IDT), 2.5 µM Alt-R™ S.p. HiFi Cas9 Nuclease V3 (IDT), 15 ng / µl HDR linear donor, 250 µM AZD7648 inhibitor (Med Chem Express), 100 mM KCl, 0.1% phenol red, 0.1 mM EDTA, and 1 mM Tris (pH 7.5). The RNP complex was formed by incubating Cas9 protein, sgRNA and ddH2O for 10 minutes at room temperature before adding the additional injection mix components. Approximately 200 embryos were injected by a single investigator. Healthy embryos exhibiting widespread mStayGold fluorescence were selected at 24 hpf and raised to adulthood. At two to three months of age, fish were screened for germline transmission. Fluorescent progenies were used to establish stable lines after correct integration of the mStayGold sequence at the targeted locus was confirmed by PCR and amplicon sequencing.

#### Generation of Tol2 plasmids

Plasmid constructs for tol2 transgenesis of *Tg(eef1a1l1:erk-ktr-neongreen-neongreen), Tg(eef1a1l1:2xmem-stayGold),* and *Tg(eef1a1l1:2xmem-mChilada)* were assembled using isothermal assembly(Gibson *et al*., 2009; Rabe and Cepko, 2020). For the generation of pDQM005 (*eef1a1l1:2xmem-mStayGold-mStayGold*) a base plasmid was restriction digested with NcoI and SnaBI and synthetic DNAs encoding mStayGold-linker-mStayGold were subcloned into the linearized plasmid using isothermal assembly. The *eef1a1l1* promoter was a gift from Dan Wagner(Aponte-Santiago *et al*., 2026), mChilada is an unpublished red fluorescent protein that was a gift from Nathan Shaner, and tandem mStayGold was synthesized as two overlapping gene blocks (Twist biosciences) based on the Miyawaki lab’s variant, optimized for zebrafish expression using iCodon (Ando *et al*., 2024; Tschanz, Matus and Swinburne, 2025). See Text S1 for sequences.

#### Morpholino injections

Splicing morpholino oligo nucleotide targeting *adgrg6* (Gene Tools) was resuspended in water at 1mM stock concentration (Geng *et al*., 2013). The morpholino injection solution was prepared as follows: 1.25 ng/nL of *adgrg6* morpholino, 3 ng/nL of the zebrafish *p53* (Gene Tools), Cascade blue at 0.1%, and 1x Injection buffer (100mM KCl, 0.1% phenol red salt, 0.1mM EDTA, 1mM Tris pH 7.5). 2nL of the morpholino solution were injected at 1-2 cell stage in the yolk, near the embryo’s margin. Morphant embryos had a slower ear development; thus, the embryos were shifted up to 31°C for 40 hours to reach the same ear stage as the wildtype embryo inner ears.

#### Immunohistochemistry (IHC)

Immunohistochemistry were performed as described previously (Inoue and Wittbrodt, 2011). Embryos were fixed in 4% PFA for 2hrs at room temperature or overnight at 4°C on a nutating mixer, then washed and stored in 1X PBS to stop fixation. For immunostaining, the fixed embryos were incubated in 150mM Tris-HCl pH9, for 5 minutes then an additional 5 minutes in 70°C. Embryos were incubated in blocking buffer (PBS, BSA, DMSO, and 0.8% Triton) for 3hrs at 4°C before they were treated with the primary antibodies (see table) in immunostaining buffer (PBS, BSA, and 0.8% Triton) overnight. The primary antibody was washed in PBS and Triton in five 1-hr intervals before incubated in the secondary antibodies, in immunostaining buffer, overnight.

#### In situ Hybridization Chain Reaction (HCR)

Embryos were fixed in 4% PFA for 2hrs at room temperature or overnight at 4°C, and fixation was stopped with washes in 1x PBS. Following fixation, the embryos were dehydrated with methanol and PBS-Tween washes, for 5 minutes per 25% increments of methanol concentration. The embryos were then treated for the detection stage, amplification stage, and finished with the wash stages(Choi *et al*., 2018).

#### Genotyping

We identified *fgfr2 ^hu2987/hu2987^* mutants by curved pectoral fins before the SCC phenotype became apparent and confirmed their identity by genotyping (Figure S3B-C). General genotyping assay was based on ZIRC’s protocol: https://zebrafish.org/wiki/_media/protocols/genotyping/zirc_genotyping_a_h_combined.pdf. Genomic DNA for genotyping was prepared from whole embryos or adult fin clippings. Prior to sample collection, embryos and adult fish were anesthetized in tricaine. Tissue samples were lysed in 50 µL of lysis buffer (10 mM Tris-HCl, pH 8.0, 50 mM KCl, 0.3% Tween 20, 0.3% NP-40, and 1 mM EDTA) and incubated at 98°C for 10 min. Following the addition of 5 µL of proteinase K (20 mg/mL), samples were incubated overnight at 55°C. Proteinase K was subsequently heat-inactivated at 98°C for 10 min. The resulting lysates were diluted 1:20, and 2.5 µL of diluted lysate was used as template for PCR. PCR amplification was performed using Phusion Flash High-Fidelity PCR Master Mix. PCR products were resolved by electrophoresis on 0.8% agarose gels and purified using the Monarch Spin DNA Gel Extraction Kit. Purified PCR products were submitted to the UC Berkeley DNA Sequencing Facility for sequencing.

#### Pharmacological perturbations

Embryos were immersed in Danieau buffer containing 1x Pen/Strep (Gibco) and small molecules at the following concentrations: Forskolin: 50μM final (Selleckchem; S22449); IBMX: 100μM final (Tocris; 2845); Su5402: 20-50μM (Tocris; 330). The final DMSO concentration was normalized to 1% for all pharmacological treatments and the DMSO controls.

#### Cardiac injections

Cardiac injection solutions were prepared with a cardiac injection buffer (134mM NaC, 2.9 mM KCl, 1.2mM MgCl2, 2.1mM CaCl2, 0.05% phenol red salt, 10mM HEPES pH 7.6) and recombinant protein rM Fgf10: 25μg/μL, (Peprotech; 450-61-25-μg) or 1.2 ng α-bungarotoxin protein. 2nL of the injection solution was injected in the embryos, bringing the final rM Fgf10 injected concentration to 50ng/nL.

#### Brightfield and confocal live imaging

For brightfield imaging, embryos were anesthetized in 0.02% tricaine (Sigma-Aldrich; E10521) on a MVX10 stereo microscope (Olympus) at 165x magnification using a 2x/0.5NA objective. For confocal live-imaging of fluorescent markers, embryos were anesthetized and immobilized in tricaine for shorter time-period imaging or cardiac injections of 1.2 ng α-bungarotoxin protein for extended time-lapse imaging (Swinburne *et al*., 2015). The embryos were mounted in 1.2% agarose with 22×22mm number 1.5 glass coverslip and imaged on Zeiss LSM 980 with Airyscan 2 and a 40x/1.2NA objective. For short, time-point imaging, embryos were imaged at stages 48-53hpf to capture the extension stage, 54-55hpf for the contact stage, and 56-57hpf for the fused stage of the anterior and lateral SCC buds. For overnight time-lapse imaging, the embryos were imaged between 52 and 66hpf and simultaneously incubated at 28.5°C.

#### Image analysis

Imaging data were processed in ImageJ/FIJI (Schindelin *et al*., 2012) when measuring membrane signal intensities. Signal intensities were measured by acquiring max signal intensity projections of three 1µm z-slices of an SCC bud. Line traces were then drawn on tip cells in the apical, lateral, and basal membrane, as well as a line trace in the endolymph or perilymph to acquire the background value. In the contact stage, line traces of the tip cells that are touching the lateral bud’s apical membrane were divided by two (Figure S1C-C2). For analysis, the background’s mean signal intensity value was subtracted from the membrane values. IHC pERK signal measurements were done by segmenting tip cell nuclei in the DAPI channel, then a line segment in the perilymph was subtracted from the nuclei values.

Cell segmentation of ERK-KTR was performed using arivis Vision4D. Fluorender was used for 3D rendering of time-lapses and time-point images (Wan *et al*., 2017). Lamellipodia were manually counted and binned into 52 to 58hpf and plotted on Prism. Measurements of signals were plotted on Prism and the statistical significance were calculated using the Mann-Whitney test and Wilcoxon matched-pair tests.

## Declaration of generative AI and AI-assisted technologies in the manuscript preparation process

During the preparation of this manuscript, the authors used ChatGPT to identify repetition and redundancy in the writing, which were then reviewed by authors during editing. ChatGPT was also used to help determine the best statistical tests to use, as well as help identify relevant published literature for study and reference. The authors reviewed and edited the output as needed and take full responsibility for the content of the published article.

