## Supplementary material for "Adgrg6 and Fgfr2 form a morphogenetic AND gate for epithelial fusion": Table S1

**Table S1. Primers used in this study, related to STAR Methods**

| Primer | Sequence |
| --- | --- |
| mutant identification | |
| forward genotyping primers for *fgfr2(hu2987)* | 5’ CCAAGCATGCAGTTCCCTAG 3’ |
| reverse genotyping primers for *fgfr2(hu2987)* | 5’ ATCAGATGACAAAGGCGTGC 3’ |
| homozygous genome edit identification | |
| forward genotyping primers for *cldn7b* | 5’ TAACAATGACCTACAGGCTGGG 3’ |
| reverse genotyping primers for *cldn7b* | 5’ ATAGCGGTAGTTCACAGTCAGG 3’ |
| forward genotyping primers for *arpc3* | 5’ AAGGAGAGAAGGAGATGTACACG 3 |
| reverse genotyping primers for *arpc3* | 5’ ATGCATACACTTTGGCTCTAGG 3’ |
| forward genotyping primers for *lamc1* | 5’ GATCCAGGAGATTCGAGCAGAC 3’ |
| reverse genotyping primers for *lamc1* | 5’ GCTTCCATCGCCCTTATACTGG 3’ |
| reverse genotyping primers for mStayGold | 5' GCTTCCATCGCCCTTATACTGG 3' |
| forward primer for NLS-NES-ERK-mNerongreen | 5' CCACTAGTATGGTGAGCAAGGGC 3 |
| reverse primer for NLS-NES-ERK-mNerongreen | 5' TTTGTACAGCTCGTCCATGC 3' |
