## Supplementary material for "Adgrg6 and Fgfr2 form a morphogenetic AND gate for epithelial fusion": Text S1

### Fluorescent protein sequences with linker sequences:

#### 2xLnk-mStayGold-tdtomLinker:

ggtccgcagaaacttatcaatcaCTAGTGCCACCATGGGCTGCATCAAGAGCAAGCGTAAGGACAAC
CTGAACGACGATGAGGCTGCAATGGGCTGCATAAAGTCTAAGCGTAAGGACAACCTTAAC
GATGACGAGGGAGCAGCAGCACCCGCTGCTGCAAGCATGGTAAGCACAGGAGAAGAGCT
CTTCACAGGTGTGGTACCGTTTAAGTTTCAACTGAAGGGTACTATAAACGGGAAGTCCTTT
ACGGTCGAAGGAGAAGGTGAGGGTAACTCTCATGAAGGTTCCCACAAAGGAAAATACGTT
TGTACCAGCGGAAAACTGCCTATGTCTTGGGCCGCTTTGGGAACCAGCTTCGGATACGGC
ATGAAGTACTACACCAAGTATCCTTCTGGGCTGAAGAATTGGTTTCATGAGGTAATGCCTG
AAGGATTCACCTATGATCGTCATATCCAATATAAGGGCGATGGGTCGATCCATGCAAAGCA
TCAACATTTCATGAAGAACGGCACATATCATAACATCGTTGAATTCACCGGGCAGGATTTCA
AGGAGAACAGCCCTGTTCTGACCGGAGACATGGATGTAAGCCTGCCAAATGAAGTTCAGC
ATATTCCCATCGACGATGGGGTGGAATGCACGGTCACACTGCAATACCCACTGCTGTCCG
ACGAAAGTAAGTGTGTGGAGGCATACCAGAATACCATCATTAAGCCCTTGCATAATCAACC
GGCTCCTGACGTCCCATTCCACTGGATCCGCAAGCAGTATACCCAGTCCAAGGATGACAC
GGAGGAGAGAGATCACATCATACAGTCCGAAACCCTTGAAGCTCACTTGCCGTGGCATGA
GCCAAGCGCTTCCGCTGTC

#### tdTomlinker-mStayGold:

CCGTGGCATGAGCCAAGCGCTTCCGCTGTCGGTCACGGAACCGGATCTACCGGTTCCGG
ATCGTCCGGAACAGCCTCCTCCGAGGATAACAATATGGTTTCCACCGGTGAAGAACTGTTC
ACTGGAGTCGTCCCATTCAAGTTCCAGCTCAAGGGAACCATCAATGGAAAGTCCTTCACCG
TCGAGGGAGAGGGCGAAGGAAATTCTCACGAAGGTTCCCACAAGGGTAAGTACGTCTGCA
CCTCCGGGAAGCTGCCTATGTCTTGGGCTGCTTTGGGAACATCTTTTGGATACGGTATGAA
GTATTACACCAAGTACCCCTCCGGACTGAAGAACTGGTTCCATGAAGTCATGCCTGAAGGA
TTTACCTACGATCGTCACATCCAGTATAAAGGAGATGGATCCATTCATGCTAAGCATCAGCA
TTTTATGAAGAATGGAACCTACCACAATATCGTCGAATTTACCGGGCAGGACTTCAAGGAG
AATTCACCCGTGCTCACAGGTGATATGGATGTCTCCCTGCCAAATGAGGTCCAGCATATCC
CTATCGACGATGGAGTCGAATGTACCGTTACCCTGCAGTATCCCCTGCTGAGCGATGAGT
CCAAGTGCGTCGAAGCTTACCAGAATACCATCATTAAACCACTGCATAATCAGCCTGCTCC
TGATGTTCCTTTCCATTGGATCCGTAAACAGTACACCCAATCCAAGGATGATACGGAAGAA
CGTGACCACATCATCCAATCTGAAACACTGGAAGCTCACCTCTAAgaattcatacgtatccggaaccg
gtgatccagacatgataag

#### Linker-mNeonGreen:

ggcGGatccggtggatccggtggatctgtTagCaagggcgaggagGACAAtATGGCCTCtCTGCCCGCAACAC
ACGAGCTGCATATTTTCGGAAGCATCAAcGGcGTGGATTTCGAtATGGTtGGgCAaGGaACTG
GAAACCCAAATGAcGGaTACGAGGAACTGAATCTGAAGTCAACCAAAGGCGACCTCCAaTT
CtcaCCTTGGATTCTcGTtCCCCAtATTGGCTATGGaTTTCATCAaTATCTGCCaTAtCCTGAtGG
AATGTCACCATTTCAaGCcGCTATGGTGGATGGATCTGGCTACCAaGTCCACcgcACCATGC
AaTTTGAGGACGGcGCCtccCTGACTGTGAACTACCGCTATACCTACGAGGGATCtCATATCA
AGGGCGAAGCACAaGTtAAAGGaACAGGATTCCCAGCTGAcGGCCCCGTCATGACAAACTC
TCTGACCGCCGCCGACTGGAGCCGGTCCAAGAAAACTTACCCTAACGATAAGACCATCAT
CTCTACCTTCAAaTGGAGTTATACCACcGGCAACGGaAAGCGcTACAGAAGCACAGCCCGA
ACTACCTATACTTTTGCTAAGCCtATGGCTGCAAACTATCTGAAAAATCAGCCTATGTAtGTcT
TCcGAAAaACcGAattgAAGCACTCCAAAACAGAACTGAATTTCAAGGAgTGGCAGAAGGCTTT
TACCGATGTtATGGGcatggacgagctgtacaaA

#### Linker-mChilada:

ggAGCGGCaGcAcccGCcGcTGCAagcgtTagcaagggcgaggagGACAATATGGCTATTATCAAAGA
ATATATGCGTTTTAAaGTtCATATGGAGGGCAGCGTCAATGGACATGAATTTGAAATTGAGG

GcGAGGGAGAGGGCAGGCCATTCGAAGGGACTCAGACAGCGAAGTTGAAAGTTACCAAG
GGGGGACCATTGCCATTTGCATGGCACATCCTCCCGCCCCAaTTTCAATATGGTTCTAAGG
CATATGTTAAGCATCCTGCTGATATACCCGATTACTTCAAaCTgTCaTTTCCtGAgGGTTTTAC
CTGGGAACGCGAAATGAATTTTGAAGACGGCGGCGTtGTAACAGTCACACAGGACTCCAGT
CTGCAaGACGGCGAGTTTATCTACAAAGTtAAACTTCGTGGAACCAACTTTCCCTCCGACGG
GCCTGTCATGCAAAAGAAGACAATGGGGAACACCGCTTCAACcGAGCGtATGTACCCGGAA
GATGGAGCTCTTAAgGGcGAAACGAAGTGGCGTCTTAAGTTGAAAGATGGTGGTCACTACG
AGGCTGAAGTGAAGACCACGTATAAGGCGAAAAAGCCCGTACAGCTGCCTGGAGCGTACA
ATGTGGATCGTAAATTGAAGATAACCTACCATAATGAGGATTACACCATCGTGGAGCAGTA
TGAACGAGCCGAGGCTCGGCACTCAACGGGTggcatggacgagctgtacaag

**Linker-mKate:**
ggAGCGGCaGcAcccGCcGcTGCAagcGTGAGCGAACTTATTAAAGAAAACATGCATATGAAG
CTGTACATGGAAGGAACCGTGAACAACCATCACTTCAAGTGCACCAGCGAAGGCGAAGGA
AAACCTTACGAAGGCACCCAGACCATGCGCATTAAGGCCGTGGAAGGCGGCCCGCTGCC
GTTCGCTTTCGATATTCTTGCGACCAGCTTTATGTACGGCAGCAAGACCTTTATTAATCATA
CACAGGGCATTCCGGATTTTTTTAAACAGAGCTTTCCTGAAGGCTTCACCTGGGAACGTGT
CACCACCTATGAAGATGGAGGAGTGCTGACCGCAACCCAGGATACCAGCCTTCAGGATGG
CTGTCTGATTTACAACGTCAAGATTCGTGGCGTGAACTTTCCGAGCAACGGCCCGGTCATG
CAGAAAAAGACCCTTGGATGGGAAGCTAGCACCGAAACCCTGTACCCGGCGGATGGTGG
CCTGGAAGGCCGTGCGGATATGGCTCTGAAGCTGGTGGGTGGCGGCCACCTGATCTGCA
ACCTGAAAACCACCTACCGTAGCAAGAAGCCGGCTAAAAATCTGAAGATGCCGGGCGTCT
ATTATGTTGATCGTCGTCTGGAACGCATCAAGGAAGCGGATAAAGAAACCTATGTGGAACA
GCATGAAGTGGCTGTCGCGCGTTACTGCGATCTGCCTAGCAAGCTGGGTCATCGC

#### Tagged genes’ sequences:

**Lamc1 last exon:**
Gtaacatcgataaggtggatctgagcaagctgaatcagatcgacaacgctctcaaagatgccaaggacaaaatggcgggaagtg
agctggacaggaagctgaaggagctgaacgacatcgccaagagtcaggaggacatgatcagcgactacgaccgtcagatccag
gagattcgagcagacattgccaacctgaacgacatcaagaacactctgcccgagggctgctttaacacgccgtctctagagcggcc
a

**Lamc1 3’ UTR:**
taacctcctacagcaacctaacctaacctccaatccacagcgctacgtctgccttacactccaccaaaacggcctttcccagtcttgcct
ttcgtttccttttactagcttactgttcgtatttctacacgtttcttggaaatcatcttttacaaacggaagacaaaagcagcttttaattgtgatat
gcagaaatgctacgtgaagagaaatccaagttatggcgctcaccagccgtgtgtgtgtttgtgtgcgtttgtctatgtatgtgtgtgtgtgtg
tgtgtgtttgcgtagtagcaagaggtaagaggccacatgactgcaccacctccagttcttcttctcatacttttacaacacaatctgaatga
tagtaaagcgtttgtttgaggaagtttgctacttaagctagtgtatatcatcatcatcatcagtaacgctattcgctcaaagctaacagtgaa
ggattcttaatttgctctattttcggccctcgtttttaaagtgtcacgtacatacagtatttcagttcatgtatatatgaatagttcaacgcggag
aatgaaagtccctgcatggagcgcgacatttcagttttgcgttgttatttttcagacgctgctgctgctgctttattaaaggtgtcctgcgattc
gcattaacacgaaaaacacgcaaaactcaacactatgcaactttgtacattggcgtagcaagacttttatctgatacactggtgctaata
attatttcaaatgttatatttttgtgtgaatgttattttttttctttattttttattattataatatagagttgaggaactgttatttgtgtaaatatgcttcaat
gattcaggaatggctgattttttatttttattttttaactcagccagccacctcaccggttcacaaaataaaaaatcagctaaaatttcttgcat
aatatatatatatatatatatatatatatatatatat

**Arpc3 left homology arm:**
ctaaaggattttttgctgttttcttgcattgggacgtttttttaaatgacagtgaaggaaaaatgtgcttcaaagtagttactgtaatgcaaaca
agaagaaccgagggaaaaaaatcaaggaaagattgcttaaggcacattttttttactttttaaggtcacattccttttcatgatagttaaaa
catttgtctacaagtgttttttttaatgacaattaaaccaatttttcttttcagattatactgtaaaatagaacttctgaacatttatatttgtgttgct

ctcaaacgaactctctgccacaaactgaatattatttacaactttattacctgtttttcacagcctatgcaggttctgttcactaaagtagacg
tgcgcgcgtctatcatttaagtagcaatgaggtaacagctcacggtcagcagctcacgtcacttgtgatttcccggccgcaaatacagt
attatatgaagacaaaaatgacatttttaggtgaattgtaccttataagtacagtatgtgactcttttaatatcatttggaggtgtccatgtcgc
tgagcaacccatgtgaaacaatgaaaagactcgtgcagccgcctttgcttcttttctgaacttgaaaatatgacagcagcagttggcag
aaacatagaaatgttggattaagatcgtctagcgggtcaaatcgagatcgcaatcttttttcaattaattgtgtattcagctattattttctcaa
tcacatttctaaagtcattatTataatgttcaacctgtatgtttgttcTagaaagttttgcattatatggaaacattttaaataaaattGaaaca
ttttattaaattgtactacattgtacactgtagaatatatgttccctaaaatactcacaccaaaattcacaaaaacattttgacaaacagtga
ttatttaataacactttatttttttttatctacagtggtgggtgtgttttgtaaagaaacagttcatgaacaaaagtctgtctgcaccgggccag

**Arpc3 right homology arm:**
Taagaacctactcaggatctcagttggtacctctgtgcgggatgtggatggatattttttttgtctgtctgttttctttaatgtttatgcaaacctgt
ttacccttattcagattttgtactggttatatcaagtgtatttgatttctgttctgtcatgtataacagcagatgatcaaataaaagtctattgaag
agaaacagtattattattagcatctaaagacacgtcagttttctgatttagcttttaatattatattttcagtattgtagccatacagtatgtgggt
caaagatgtaaaaagcttttatgagtttctatttcagttggtttccaagacaacattttctcatctgatatacaagacaaatttatttatgtagc
acatttcatacacaatggtaattcaaagtacttcacataaccaggaataaaagaaacaggtataagaaaataaaaacaacaaaga
ataaaaatagattaaaatgtgttgaaagtctcaaacgaaagaaaaagaaaagaaagacacaatagtgtgatctgttgaacgaagc
acagggctcattcagtaaaggcacagctaaactgatgtgttttgagtcttgagtagaacgtgcctaatgttggagcacatctgatcatttct
ggaagctgatttcagcagctaaag

**Cldn7b left homology arm:**
Ttggcctacaagcagttgcaggctaacaaggaccatgtgtggatcaccacagaatacatttagctagggcatactttgcttttaattata
acagtttttctttagtttctctttaactgtttcatgaaaatgaaacctaagaaattaaacttccatttacgaccccaacgttatataaataaaca
agcaaaatgctgaggtatatttagttttatttcccagtgatgggttgcagcttgaagggcatccgctgcgttaaacatatgctggacaagtt
ggcggttcattccactgtggcgatcccagattaataaagggactaggccgaaaagaaaatgaatgaatgaatgaatgaatgaatga
atatttcgttttggttggaatcatggtgtaagtgttctagaattctaactgaggctgcatttcattagaagatttcatctctatgccataataaag
ggggatgaaggagtaggggaccaaaaaccagacaaaatatgttcattgacttctgctataacaaatgattaaatgtgcaagaaaaat
tatgttcagcacttgtacccaaaaatatctacaattctaaaggtttgtctattaatgtgttaagcgagtagattcagctagcaacaacactgt
gaagtgttttttgtaaaaaacaaaaggagatgtcatcaaaatgaagtgtcccccgttgacctatcttctgtttcttttattgaacacaatgca
aaggaaactgaaagctcataatataatataatattctctctctgtagGTATGAATTTGGTGCAGCTATTTTCATCGCC
TGGGCTGGTGCATTTCTCGATATAATGGGTGGAGGCATGTTGGCCTCTTCTTGCTCAAAGG
GTCAGTCATCTCCTAATTACCCTAAGTCCTCCAGACCCGTCAAGTCCTCCAGACCACCCAG
CAGCAGCAAGGAATATGTT

**Cldn7b right homology arm:**
GCCATTTGTTCACGACCattAAAGGACATGATCAATCCCAGAGTATGGGTAGAAGTTTGCCCT
GTCAGCTGATATGAGATCTGTTTAATTTGGTTTGTATGTTTGACTATAGATAGAAAAAACAGCT
CAGAAAGGTATTTTTGGCCAACTTTTACTTGTGTTCTGATACAGCAGCCCACCAAAAATGGT
CACTTCTTTCTTTTGGTTAGCTCCTTGTTCCACCTTCCCCACCCCCGATTATAAAATGTGAGT
TTGCAAAGGGGCTTCTTCCCCAGAGTCTTCCTCATTTCAGATTACTGTCACCTTTAGTGAAC
ATGAAAGAGGGAGACCTGCTCAGGGAAAAATCATTACTCATACTGCTCTGTTACACCAAATC
TCTGCTTCCAGCTGTTAAACCCTTGCTTGCATCATTTTAGGAACTGCGCCAGACACTGAGGT
GCTTATGA

**i-codon gcAMPing (cAMP sensor):**
gccaccATGGGTTCTCATCATCATCATCATCATGGTATGGCTAGCATGACTGGTGGACAGCAAA
TGGGTCGGGATCTGTACGACGATGACGATAAGGATCTCGCCACCATGGTCGACGAGGATGC

TGCCTCCTACGTTAGAAAGGTTATTCCAAAAGATTATAAGACAATGGCTGCTCTGGCCAAGG
CCATCGAAAAGAATGTGCTGTTTTCACACCTTGATGATAACGAGAGAAGTGACATTTTTGATG
CTATGTTTCCAGTCTCCTTTATTGCTGGAGAGACGGTTATTCAGCAAGGTGATGAAGGGGAT
AACTTCTATGTGATTGATCAAGGAGAAATGGATGTCTATGTCAGTTGGCCTGTCTATATCAAG
GCCGACAAACAGAAGAACGGCATCAAGGCGAACTTCAAGATCTGGCACAACATCGAGGAC
GGCGGCGTGCAGCTCGCCTACCACTACCAACAGAACACCCCCATCGGCGACGGACCCGT
GCTGCTGCCCGACAACCACTACCTGCTTGTGCAGTCCTCGCTTTCGAAAGACCCCAACGA
GAAGCGCGATCATATGGTCCTGCTGGAGTTCGTGACCGCCGCCGGGATCACTCTTGGCAT
GGACGAGCTGTACAAGGGCGGTACCGGAGGGAGCATGGTGAGCAAGGGCGAGGAGCTGT
TCACCGGGGTGGTGCCCATCCTGGTCGAGCTGGACGGCGATGTAAACGGCCACAAGTTCA
GCGTGTCCGGCGAGGGTGAGGGCGATGCCACCTACGGCAAGCTGACCCTGAAGTTCATCT
GCACCACCGGGAAGCTGCCCGTGCCCTGGCCCACCCTCGTGACCACCCTGACCTACGGC
GTGCAGTGCTTCAGCCGCTACCCTGACCACATGAAGCAGCACGACTTCTTCAAGTCCGCCA
TGCCCGAAGGCTACATCCAGGAACGCACCATCTTCTTCAAGGACGACGGCAACTACAAGAC
CCGCGCCGAGGTGAAGTTCGAGGGCGACACCCTGGTGAACCGCATCGAGCTTAAGGGCA
TCGACTTCAAGGAAGACGGCAACATCCTGGGGCACAAGCTGGAGTACAACGGTTGGGCAA
CCAGTGTTGGGGAAGGAGGGAGCTTTGGAGAGCTGGCTTTGATTTATGGAACACCCAGAG
CAGCCACTGTCAAAGCAAAGACAAACGTCAAACTGTGGGGCATCGACCGAGACAGCTACC
GAAGAATCCTCATGGGAAGCACACTGCGAAAGCGTAAGATGTATGAAGAATTCCTTAGTAAA
GTGTCTATTTTAGAGTCTCTGGACAAGTGGGAGCGTCTCACAGTAGCCGATGCATTGGAGC
CTGTCCAGTTTGAAGATGGACAGAAGATCGTGGTGCAAGGAGAACCAGGGGATGAGTTCTT
CATCATTTTAGAGGGTACAGCTGCTGTGCTCCAGCGTCGGTCAGAAAACGAAGAATTTGTT
GAAGTGGGACGACTGGGGCCTTCTGATTATTTTGGTGAAATTGCCCTGCTGATGAATCGTC
CTCGGGCTGCCACTGTTGTTGCCCGGGGCCCTTTGAAGTGCGTTAAGTTGGACCGTCCTC
GGTTTGAACGCGTCCTTGGCCCGTGCTCAGACATCCTCAAGCGAAACATCCAGCAGTACAA
CAGCTTCGTGTCCCTGTCCGTC

**reporter-NLS-NES-ERK (ERK-KTR):**
Gccatgaagggccgaaagcctcgggacctggaacttccacttagcccaagcctgctgggtggccagggacctgaacggactcca
ggatcaggaacaagctctggtcttcaggcaccggggccagcgctttcgcccagcaagcgtagcggtctcgaggacccagcgacgc
catcgaagaagccacgtaccccatcggtgtcgtcaaggctggagcgcctgaccctccagtccagctttcaattcccatccactagtatg
gtgagcaagggcgaggagctgttcaccggggttgtgcccatc
